# Molecular transitions across adolescence in the rat orbitofrontal cortex

**DOI:** 10.64898/2026.12.07.772088

**Authors:** Alexandra Udachina, Diana Vera Cruz, Mark Minogue, Nasser Elhajjaoui, Justin Hill, Stefanie Simpson, Stephanie Groman, Zhuzhu Zhang

## Abstract

Adolescence is a sensitive window for the maturation of higher-order cognition and for the emergence of psychiatric disorders, yet the molecular programs underlying adolescent brain development remain poorly defined compared with embryonic and early postnatal stages. Here, we generated a single-nucleus RNA-seq atlas of the developing rat orbitofrontal cortex (OFC), profiling over 170,000 nuclei across six timepoints from postnatal day 30 to 120 that span behaviorally relevant adolescent stages into adulthood. We resolved 26 transcriptionally distinct cell types and identified more than 3,000 genes with significant age-associated expression changes. Among all cell types, L2/3 intratelencephalic (IT) projection neurons and oligodendrocytes underwent the largest adolescent transcriptional shifts. Functional enrichment of age-associated genes and inference of cell-type-specific gene regulatory networks revealed the biological processes and regulatory programs that accompany these changes. Together, this atlas provides the first high-resolution, cell-type-resolved transcriptomic resource of the developing adolescent rat brain and a framework for dissecting the molecular basis of adolescent cortical maturation during this period.

## Introduction

Adolescence is the developmental transition from childhood to adulthood which is marked by extensive behavioral and neural changes^1,2^. Late maturing regions such as the prefrontal cortex undergo synaptic pruning, myelination, and maturation of the inhibitory system during this developmental period; these processes are hypothesized to underlie the age-related changes in executive functions (such as response inhibition, cognitive flexibility and reward guided decision making^3–6^) that occur during adolescence. Adolescence is also a period of heightened vulnerability to psychiatric illness^7,8^, with altered maturation of prefrontal circuits during this window having been proposed as a contributor to this vulnerability^2,9^. Defining the molecular programs that accompany normative adolescent brain development is therefore a prerequisite for understanding how they are disrupted in psychiatric disease.

Bulk transcriptomic and proteomic studies have revealed that the activity of genes associated with neurodevelopmental functions continues to change across postnatal development^10,11^. However, these methods are limited in that they cannot distinguish gene expression changes associated with distinct cell types in the same tissue. Single-cell transcriptomic profiling efforts have revealed significant cell type heterogeneity across the brain^12^, underscoring the importance of studying neurodevelopmental processes at cell type resolution. While a number of time-course single cell transcriptomic profiling studies have been performed, their sampling is concentrated in embryonic and early postnatal life^13,14^. A detailed molecular dissection of adolescent neurodevelopment at cell type resolution, as has been done for earlier developmental stages, is currently lacking.

A further obstacle is a mismatch between the species used for molecular and for behavioural work. The mouse has become the dominant species in molecular neuroscience, largely because of its genetic toolkit^15^. Rats, however, remain the preferred species for many complex behavioural paradigms, with many rodent studies of adolescent cognitive development having been performed in rats^1,6,16,17^. The two species can differ markedly in cognition, impulsivity and addiction-related behaviour^15^, meaning that molecular findings from mice cannot be assumed to explain behavioural development measured in rats. Existing single-cell resources for the rat brain remain limited to adult tissue^18,19^, making it challenging to connect developmental behavioral phenotypes to molecular changes.

The current study sought to address these gaps by performing profiling of the rat orbitofrontal cortex (OFC) across late postnatal development at single-nucleus resolution. We generated a cell type resolved transcriptomic atlas encompassing 176,565 nuclei spanning 26 cell types at 6 timepoints across childhood, adolescence, and early adulthood, providing the first developmental single-nucleus transcriptomic time course covering postnatal development in the rat brain. Using this data we identify over 3000 unique genes with significant temporal changes in gene expression at cell type resolution, and characterize the developmental trajectories, functional enrichment, and gene regulatory networks (GRNs) associated with these genes. Together, these data provide a characterization of the transcriptomic features associated with adolescent maturation of the rat OFC.

## Results

### Single-nucleus transcriptomic atlas of the rat orbitofrontal cortex across adolescent development

To characterize the transcriptional dynamics during adolescence, we generated a single-nucleus RNA sequencing (snRNA-seq) dataset from the rat orbitofrontal cortex (OFC) spanning early adolescence to young adulthood (Fig. 1A). OFC tissue collected from male and female Long Evans rats at ages that spanned childhood (P30), adolescence (P50-P65), and adulthood (P80, P95, and P120) underwent nuclei isolation, library preparation, and sequenced, generating transcriptomic profiles for 275,411 nuclei across 27 animals. After quality control filtering to remove low-quality nuclei and doublets (see methods), 176,565 nuclei were retained for downstream analysis.

**Figure 1:**
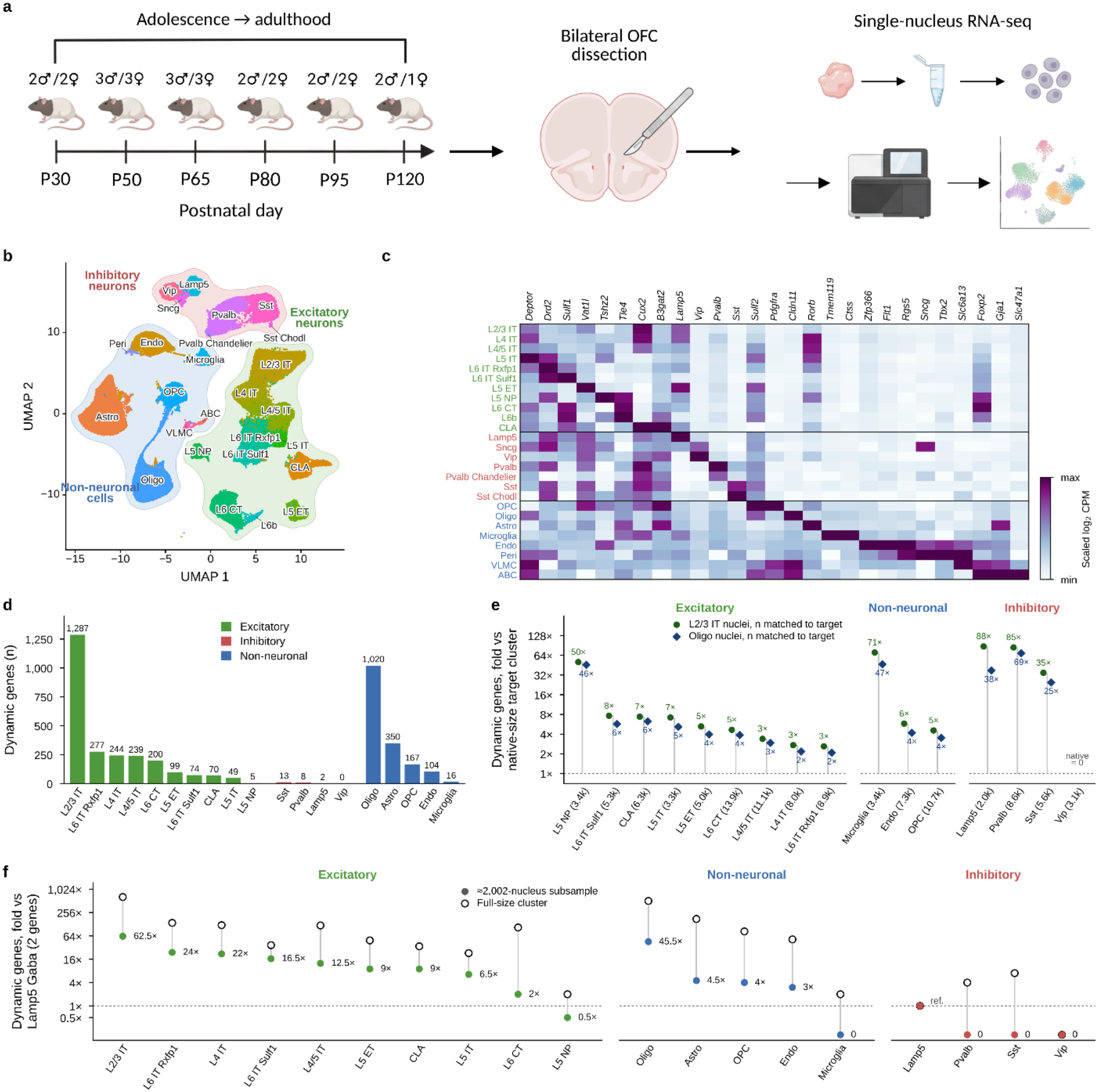
A single-nucleus RNA-seq atlas of the rat OFC across adolescence. a) Study design. Long-Evans rats were sampled at six postnatal ages (P30-P120; sex counts shown above each age). Bilateral OFC was dissected and processed for snRNA-seq. b) UMAP of 176,565 nuclei after QC, coloured by cell type. The shaded regions mark the excitatory, inhibitory and non-neuronal classes. c) Expression of marker genes across 26 annotated cell types. Pseudobulk log2CPM (counts summed over all 27 animals) is min-max scaled per gene. Row labels are coloured by class. d) Number of dynamic genes per cell type from the GAM age model (4,224 gene-cell type combinations). e) Downsampling analysis. For each target cluster, nuclei from L2/3 IT Glut (circles) or Oligo NN (diamonds) were downsampled to the target’s nucleus count (in parentheses), and the age model was refitted. Points show the subsampled count as a fold of the target’s own count at native size (dashed line = 1x). Vip Gaba yields 0 dynamic genes at native size, so no fold is defined for it. f) Equal-size comparison. Every cell type was subsampled to 2,002 nuclei (the size of the smallest tested inhibitory population, Lamp5 Gaba). Counts are shown as a fold of the Lamp5 Gaba count (2 genes); the dashed line marks 1x. Filled points are the subsample and open circles the full-size cluster.

Unsupervised clustering of the integrated dataset resolved 32 transcriptionally distinct clusters (Fig. 1B, Supplementary Fig. 1A). Because comprehensive reference atlases for the rat remain limited, we leveraged the whole mouse brain atlas generated by the Allen Institute as a cross-species reference for cell type annotation^12^. Using the MapMyCells framework developed by the Allen Institute^20^, we mapped these clusters to 24 cell types corresponding to major cortical cell classes and subtypes, including excitatory projection neurons, inhibitory interneurons, oligodendrocytes, astrocytes, microglia, and vascular-associated cell types.

While the expression of canonical marker genes largely supported these annotations (Fig. 1C, Supplementary Fig. 1C), we were able to distinguish subpopulations at a finer resolution using marker gene expression than by MapMyCells alone within the excitatory intratelencephalonic (IT) projection neuron clusters. Specifically, cells annotated as L4/5 IT neurons by MapMyCells could be further separated into two subtypes, distinguished by their expression of *Cux2*, a marker of cortical layers 2-4. Additionally, cells annotated as L6 IT neurons could further be separated into two suptypes, distinguished by their expression of L6 IT markers *Sulf1* and *Rxfp1*. Marker gene expression in inhibitory neurons and non-neuronal cells aligned with the MapMyCells annotations, with inhibitory neurons showing broad expression of *Gad1* and subtype specific expression of the expected markers (such as *Pvalb* and *Sst*), while non-neuronal subtypes showed expression of markers such as *Cldn11* (oligodendrocytes), *Gja1* (astrocytes), and *Tmem119* (microglia)^12,21,22^. In total, our combined manual and reference based annotation yielded 26 cell types, including 11 excitatory, 7 inhibitory, and 8 non-neuronal subtypes. To further validate our annotations, we compared our clustering structure with a previously published rat cortical single-cell RNA-seq dataset^19^. Major cell classes were highly concordant across studies, while the larger scale and depth of the present dataset enabled finer resolution of transcriptionally distinct neuronal and glial subpopulations (Supplementary Fig. 1B). Sampling across developmental stages yielded broad representation of cell types across ages and biological replicates (Supplementary Fig. 1D, E), indicating that cell type composition remains broadly stable across the profiled developmental period.

Together, these data establish a comprehensive single-cell-resolution transcriptomic atlas of the rat OFC across adolescence and early adulthood, providing a foundation for identifying cell type-specific transcriptional programs that accompany cortical maturation.

### Adolescence is associated with widespread and cell type specific transcriptional changes in the OFC

Having established a cell type resolved atlas of the adolescent OFC, we next explored how gene expression changes across age in distinct OFC cell types. To identify genes with age-associated expression dynamics within each cell type, we modeled gene expression as a function of age using generalized additive model (GAM) regression, while controlling for sex and batch covariates. This analysis identified temporally dynamic genes (TDGs) in 18 out of the 19 cell types which underwent differential expression analysis (see methods). In total, we identified 3,101 unique genes with significant age-associated expression changes across the dataset, with 2,373 (76.5%) of these showing significant developmental dynamics restricted to a single cell type (Fig. 1D, Supplementary Fig. 1F). This data indicates that even at later stages of postnatal development, the OFC undergoes widespread transcriptional change, with distinct cell populations utilizing diverse maturational programs.

The greatest number of TDGs were found in L2/3 IT neurons and oligodendrocytes, while the cell types appearing to be the most transcriptomically stable over time were the 4 tested inhibitory neuron subpopulations. However, these cell types represent some of the largest and smallest populations in our dataset, respectively, (Supplementary Fig. 1G), raising the possibility that the apparent differences in transcriptional dynamics are the result of differences in statistical power. To assess whether the high TDG number in L2/3 IT neurons and oligodendrocytes could be explained by larger cell numbers, we downsampled both populations to the cell number of all other cell types and replicated our GAM analysis using these downsampled populations. Even with matched cell counts, the number of dynamic genes called for L2/3 IT neurons was between 3 and 88 fold higher than other cell types, and between 2 and 69 fold higher in oligodendrocytes, demonstrating that the high dynamic gene counts in these populations cannot be explained by greater statistical power (Fig. 1E). To assess whether the low TDG counts in inhibitory neurons could be explained by small cell numbers, we then downsampled all clusters to 2002 cells (matching the cell number of the smallest inhibitory neuron subtype, Lamp5 Gaba neurons) and again replicated our GAM analysis. For these downsampled populations, the majority of cell types, with the exception of microglia and L5 NP neurons, returned higher TDG counts than all inhibitory neuron subtypes (Fig. 1F). This demonstrates that the low TDG count of inhibitory neurons cannot be fully explained by insufficient statistical power, which is surprising given that inhibitory neuron maturation has been implicated in the closure of sensitive developmental windows in auditory and visual cortices^23,24^. Together, these results indicate that the strongest adolescence-associated transcriptional changes take place in oligodendrocytes and superficial layer IT neurons, while inhibitory neurons are largely transcriptionally stable across adolescence.

Prior work has shown sex variation in the timing of key developmental processes such as synaptic pruning^25,26^. From this, we hypothesized that adolescence-associated changes in gene expression may occur in a sex-specific fashion. To identify genes with sex-specific temporal dynamics, we performed an additional GAM fitting in which the difference in expression of each gene between males and females was modeled as a function of age, with sex and batch covariates (hereafter referred to as the sex difference model). We then compared the quality of each fit under the sex difference model to our original sex agnostic fitting by calculating the Akaike Information Criterion (AIC). Genes were classified as sexually dimorphic if they showed a significant time effect under the sex difference model, and AIC indicates a stronger fit for the sex difference model compared to the sex agnostic model. This analysis identified 24 genes with plausible sex-specific developmental dynamics (Supplementary Fig. 1H). Of note, 12 out of these 24 hits were found in microglia, and included genes involved in cytoskeleton remodelling (*Nf2, Mtpn, Cttnbp2, Robo1*), membrane trafficking (*Cltc, Tom1l2m, Pgap1, Rtn4*), and gene regulation (*Atf2, Rbm5, Eif3l*). However, for a majority of these genes, the gene expression trend primarily diverges at P120, a timepoint at which we were only able to generate a high quality transcriptome for a single female. Therefore, we cannot confidently conclude that these results represent genuine sex differences. Overall, our analysis suggests that the majority of transcriptomic changes in the adolescent OFC occur in a similar fashion in males and females.

### Expression of developmentally dynamic genes follows a unified set of trajectories

Having identified cell-type specific gene sets whose expression changes across developmental time, we then examined the trends of the developmental trajectories that the TDGs follow to achieve mature expression levels. To characterize this, we performed hierarchical clustering on the temporal GAM smooths for the pooled TDG set, and grouped genes into transcriptomic trajectories using a dynamic tree cut. This analysis resolved 11 temporal trajectories encompassing 4,198 gene-cell type combinations (26 unassigned; Fig. 2A, Supplementary Fig. 2A). The two largest trajectories, accounting for a cumulative 82% of assigned gene-cell type combinations, depict a linear increase (Trajectory 1, or T1) or decrease (T2) in expression over time. The remaining nine described more complex profiles, including early peak (T3, T9), a decelerating rise (T4), a transient peak (T8), transient dips (T5, T6), and biphasic trajectories (T7, T10, T11) (Supplementary Fig. 2A).

**Figure 2:**
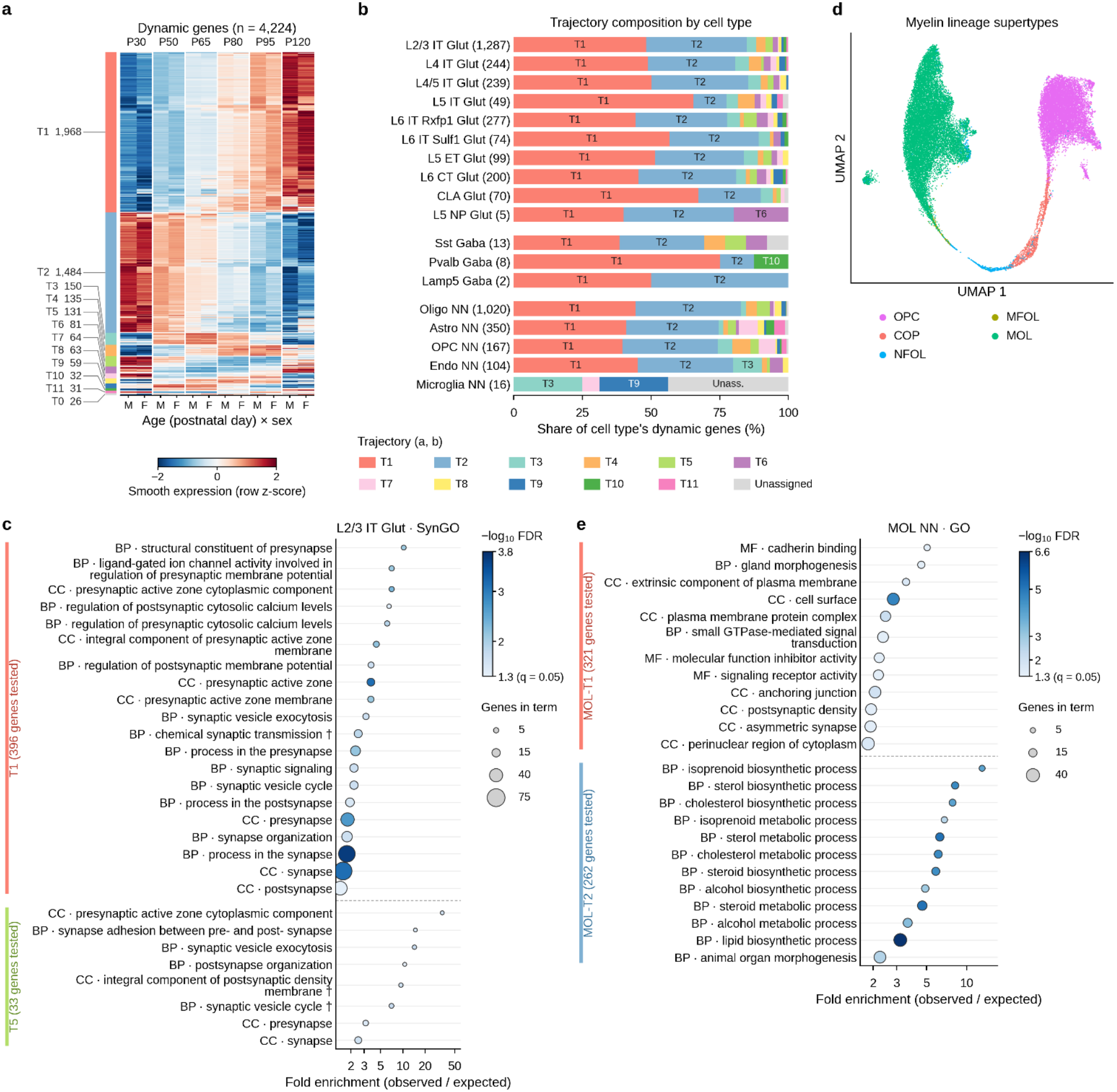
Characterization of cell type specific developmental trajectories. a) Sex-specific GAM smooths for 4,224 dynamic gene-cell type combinations (3,101 unique genes, 18 cell types), shown for males (M) and females (F) at each sampled age and z-scored per row across the 12 columns. Rows are grouped by trajectory (k30: T1-T11; T0, unassigned) and kept in hierarchical-clustering order within each trajectory. Numbers give rows per trajectory. b) Share of each cell type’s dynamic genes assigned to each trajectory. The number of dynamic genes is in parentheses. c) SynGO over-representation for L2/3 IT Glut trajectories T1 (396 genes tested) and T5 (33 genes tested). d) UMAP of re-clustered myelin-lineage nuclei (OPC NN and Oligo NN), coloured by MapMyCells supertype. 28,955 nuclei are shown. e) GO over-representation (BP, CC and MF tested as separate families) for MOL-restricted trajectories MOL-T1 (rising; 321 genes tested) and MOL-T2 (declining; 262 genes tested). In c and e, the x axis is fold enrichment (observed/expected, log scale), colour is −log10 BH FDR and dot size is the number of trajectory genes annotated to the term. All terms with FDR < 0.05 are shown.

Although trajectory assignments were for the most part evenly distributed across cell types, there were 13 instances where trajectories were present in a cell type at a proportion that significantly deviated from the global distribution (Fig. 2B). The majority of these were among glial populations: astrocytes were enriched for T7, T11 and T10, OPCs for T7, endothelial cells and microglia for T3, and oligodendrocytes for T5. Among neuronal populations, L2/3 IT neurons were depleted for T7, L5 IT neurons were depleted for T2, and CLA neurons were enriched for T1. (Supplementary Fig. 2B). In all, we find that despite the significant cell type specificity in TDG sets, the temporal expression changes occur primarily through monotonic increases or decreases across all tested cell types. This trend is more strongly pronounced among neuronal populations, whereas 4 out of the 5 tested glial cell types show enrichment for at least one complex trajectory.

### Developmental trajectories define cell type specific functional programs in L2/3 IT neurons

Having identified L2/3 IT neurons and oligodendrocytes as the cell types with the largest TDG sets, we next asked whether the transcriptomic trajectories defined above correspond to functionally coherent gene sets in these two populations. To test this, we performed Gene Ontology (GO) over-representation analysis separately for the genes assigned to each trajectory within each cell type, against that cell type’s own expressed gene set.

In L2/3 IT neurons, enrichment was concentrated in two trajectories, including T1 (monotonically rising) and T5 (transient dip) (Supplementary Fig. 2C). Both sets are dominated by synaptic annotation; most significant terms included *modulation of chemical synaptic transmission* and *regulation of trans-synaptic signalling* in T1, and *regulation of neurotransmitter levels* and *neurotransmitter transport* in T5. Notably, T1 carries inhibitory-synapse and GABA-A receptor annotation, suggesting that GABAergic input onto these neurons increases over this window. To further investigate the synaptic enrichment in L2/3 TDGs, we repeated the within-trajectory functional enrichment using SynGO, a curated ontology of synaptic gene function (Fig. 2C) T1 was enriched at both compartment root terms: *process in the presynapse* and *process in the postsynapse*, indicating that rising genes in L2/3 IT neurons encode proteins that function both pre- and postsynaptically. The strongest enrichments by fold, however, are all presynaptic; these include *structural constituent of the presynapse*, *ligand-gated ion channel activity regulating presynaptic membrane potential*, and *regulation of presynaptic cytosolic calcium levels*. T5, by contrast, was enriched at the presynaptic root term only (*process in the postsynapse* did not reach significance), with top terms by fold enrichment including *synapse adhesion between pre- and post-synapse* and *synaptic vesicle exocytosis*.

To address the similarity in functional enrichment for the two trajectories, we performed manual annotation of the 49 SynGO presynapse-annotated genes in L2/3 T1 and T5. Of the 42 presynaptic genes in T1, the largest set included release-modulating receptors and their signalling partners (the G_i_-coupled autoreceptors and heteroreceptors *Chrm2, Htr1b* and *Npy5r*, the G_q_-coupled *P2ry4*, together with modulatory factors *Gnal, Grk3 and Nr3c2*). The seven presynaptic genes of the non-monotonic module T5, by contrast, encode proteins which directly participate in the assembly and release of synaptic vesicles (*Slc17a7* (VGLUT1), *Stxbp1* (Munc18-1), *Ppfia3* (liprin-α3), *Atp1a3*, *Gnb2*, *Sptbn2* and *Cspg5*). Together, these results indicate that adolescent transcriptional change in L2/3 IT neurons facilitates synaptic maturation, with the strongest functional enrichment occurring for presynaptic genes.

### Developmental trajectories define cell type specific functional programs in oligodendrocytes

*Cldn11+* oligodendrocyte clusters can be further separated into three supertypes along their differentiation trajectory: newly-formed oligodendrocytes (NFOLs), myelin-forming oligodendrocytes (MFOLs), and mature oligodendrocytes (MOLs)^12,27^. To assess whether changes in myelin lineage composition are contributing to the TDGs called for the Oligo NN cluster, we isolated and re-clustered the myelin-lineage nuclei, and annotated them against the higher-resolution supertype layer of the MapMyCells reference taxonomy. This resolved the original cluster OPC NN and Oligo NN clusters into OPCs, committed oligodendrocyte precursors (COPs), and NFOL, MFOL, and MOL supertypes (Fig. 2D). From P30 to P120, the proportion of non-MOLs cells within the myelin lineage declined from 15.4% to 4.7%, indicating that cell type composition within the myelin lineage changes across the profiled time period (Supplementary Fig. 2D). To distinguish composition vs cell state driven effects on gene expression in the oligo NN cluster, we repeated the GAM TDG calling, trajectory clustering, and GO enrichment within the MOL pseudobulk cluster. This analysis identified 788 TDGs, indicating that significant age-dependent transcriptomic change occurs within mature oligodendrocytes.

Clustering the MOL-restricted trajectories resolved five modules (MOL-T1 to MOL-T5) (Supplementary Fig. 2E). As with the pooled trajectory clustering, the two largest MOL-only clusters represented a monotonic rise (MOL-T1) and decline (MOL-T2). In declining MOL-M2, top GO terms include *isoprenoid biosynthetic process*, *long-chain fatty-acyl-CoA metabolic process*, and *cholesterol biosynthetic process* (Fig. 2E). MOL-M2 captures the majority of the cholesterol biosynthetic pathway^28^ (Supplementary Fig. 2F), as well as the cholesterol uptake receptor *Ldlr* and the master regulator of the pathway, *Srebf2*. Genes associated with fatty-acid and phospholipid synthesis also decline (*Elovl1, Elovl6, Fa2h, Acsl1, Acsl3, Acly, Fads1*). Because cholesterol availability is rate-limiting for myelin membrane growth^29^, the coordinated downregulation of this program indicates that peak myelin lipid synthesis in the rat OFC precedes P30 and declines progressively across adolescence.

In rising MOL-M1, top GO terms include *cadherin binding*, *positive regulation of small GTPase mediated signal transduction*, and *cell surface* (Fig. 2E). MOL-M1 TDGs annotated to these terms encode cell adhesion and signalling proteins across multiple families, including cadherins (*Cdh2, Cdh6, Cdh19*), integrins and integrin-associated proteins (*Itgb5, Itgav, Fermt2*) and immunoglobulin-superfamily adhesion molecules (*Ncam1, Alcam, Neo1*), as well as genes encoding receptor-linked signalling proteins (*Igf1r, Fgfr2, Insr, Lrp6* and *Notch2*). Genes annotated to the MAPK and small-GTPase GO terms are predominantly negative regulators of those pathways (*Spred1, Spred2, Dusp3, Dusp16*). Because these pathways are required for correct sheath architecture^30,31^, the coordinated upregulation of their negative regulators may promote a decline in active myelin synthesis. Taken together with the upregulation of genes encoding adhesion proteins and the downregulation of lipid synthesis genes, this suggests that adolescent maturation in mature OFC oligodendrocytes is associated with a concurrent decrease in the rate of myelin synthesis in parallel to the physical stabilization of the myelin sheath.

### Sharing of TDGs and their developmental trajectories is driven by cell class

Most TDGs were called as dynamic in only one cell type, suggesting that the majority of adolescence associated transcriptomic changes occur through cell type specific mechanisms (Supplementary Fig. 1F). This led us to wonder whether 1) this considerable cell type specificity occurs as a result of TDGs being generally cell type specific in their expression, or 2) if TDGs are expressed more widely but only show temporal dynamics in a restricted set of cell types. To distinguish between these two possibilities, we compared the TDG set to the expressed but not significantly dynamic set of genes on the number of cell types in which their expression is detected. TDGs were consistently more widely expressed than the non-dynamic set (Fig. 3A), indicating that adolescence-associated gene expression changes occur in broadly expressed genes with cell type specific functions in development.

**Figure 3.**
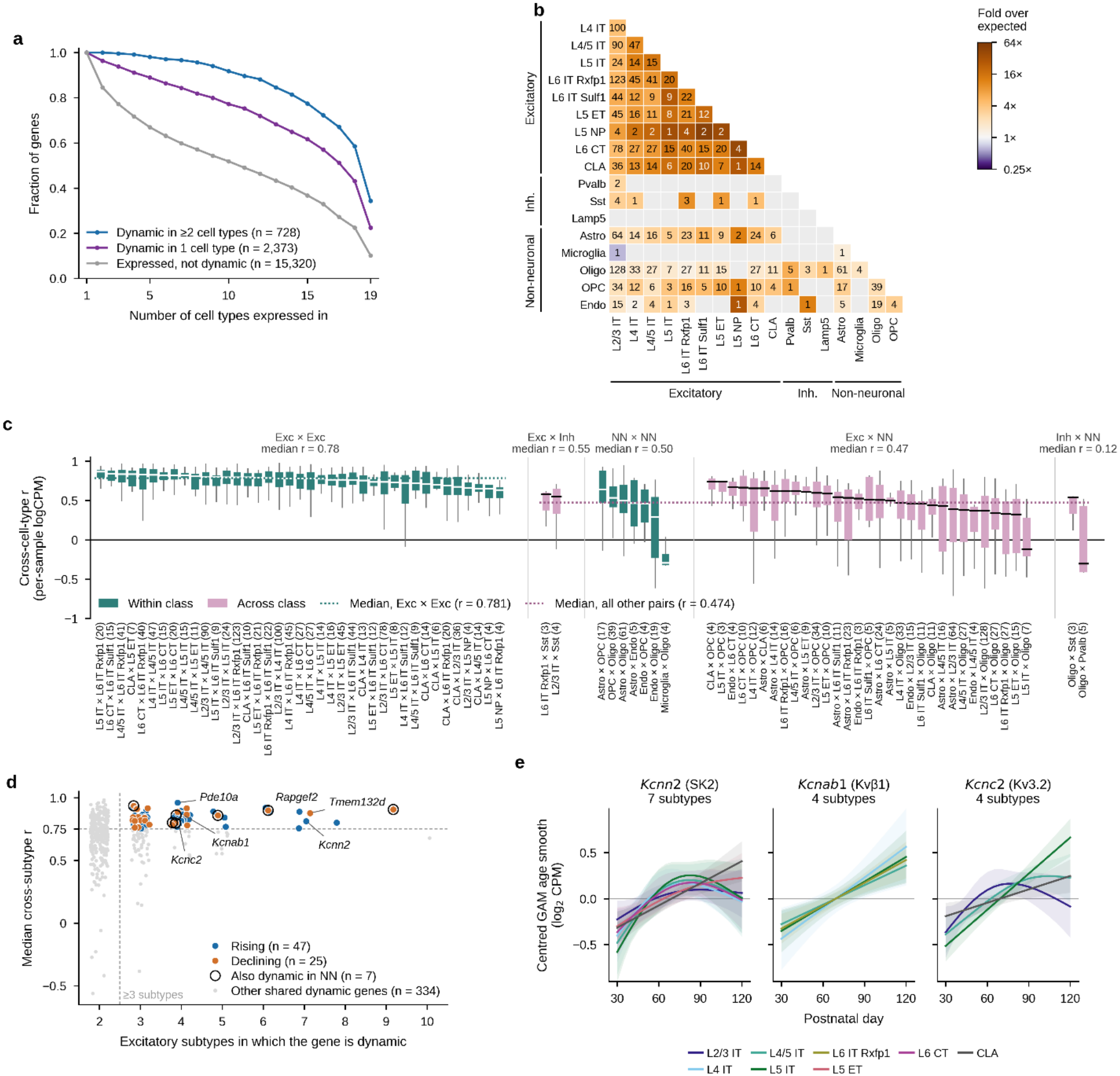
Cross-cell type sharing of dynamic genes is organized by cell class. a) Fraction of genes detected in at least x of 19 cell types, for genes dynamic in ≥2 cell types (n = 728), dynamic in one cell type (n = 2,373), or expressed but not dynamic (n = 15,320). Genes are defined as expressed when they pass expression filters to be included in differential expression analysis. b) Sharing of dynamic genes between each pair of cell types with dynamic calls. Colour is observed/ expected shared genes (log scale). The number in each cell is the count of shared dynamic genes. Grey cells share no dynamic gene (52 of 153 pairs). c) Correlation of per-sample logCPM between each pair of cell types, for each gene dynamic in both, shown for every pair sharing ≥3 dynamic genes. Boxes show the IQR, the bar marks the median and whiskers extend to 1.5 × IQR. Dotted lines mark the median correlation across all excitatory × excitatory observations (r = 0.781) and across all other observations (r = 0.474). d) For each gene dynamic in ≥2 excitatory subtypes (n = 406), the number of excitatory subtypes in which it is dynamic is plotted against its median cross-subtype correlation. Coloured points are the 72-gene excitatory core (≥3 subtypes, median r ≥ 0.75), split by net expression change from P30 to P120. Black rings mark core genes also dynamic in ≥2 non-neuronal (NN) types. e) Centred GAM age smooths (±95% CI) for three potassium-channel genes in the core: Kcnn2 (7 excitatory subtypes, median r = 0.81), Kcnab1 (4, r = 0.87) and Kcnc2 (4, r = 0.79).

Despite TDGs being largely cell type specific, a considerable number (728) of TDGs showed significant temporal dynamics in two or more cell types. To assess which groups of cell types tend to share TDGs, we identified the number of TDGs shared between each pair of cell types and calculated the fold enrichment of shared TDGs relative to the expected rate assuming independence (see methods). Out of 153 possible cell type combinations, 101 cell type pairs share at least one dynamic gene (Fig. 3B). Enrichment for cell type pairs within cell classes was stronger than for pairs drawn from different classes (with cell class referring to excitatory neurons, inhibitory neurons, and non-neuronal cells), with a median within and across class enrichment of 10.1x versus 3.1x, respectively. Notably, enrichment is consistently high across excitatory neuron subtype pairs. Taken together, this suggests that TDG sharing is influenced by cell class identity.

The presence of cell class sharing of TDGs led us to wonder whether TDGs present in multiple cell types observed similar or distinct developmental trajectories across those cell types. To investigate how the expression trends of shared TDGs converge or diverge across distinct cell types, we calculated the Spearman correlation across all cell type pairs between which dynamic genes were shared (Fig. 3C). Across the entire set the median correlation was r = 0.682, indicating that shared TDGs tend to follow comparable trajectories across the cell types in which they show significant temporal dynamics. This trend is particularly pronounced among excitatory neuron subtype combinations, where the median correlation across all subtype pairwise combinations was r = 0.781. However, correlations between non-neuronal subtypes, or between neuronal and non-neuronal subtypes displayed a markedly greater variability, with some cases showing no notable correlation or even strong negative correlations. While the majority of shared TDGs follow similar developmental trajectories, this indicates that in some cases, especially in TDGs shared between cell types of different classes, TDGs may change over time across multiple cell types through drastically different trends. For example, *Grik1* (encoding the GluK1 kainate receptor subunit) declines in L4/5 IT and claustral projection neurons while rising in oligodendrocytes, and *Gfra1* (encoding the GDNF co-receptor GFRα1) does the reverse, rising in L4 IT and L6 CT neurons and declining in oligodendrocytes (Supplementary Fig. 3A, B). Taken together, this suggests that where TDGs are temporally dynamic in multiple cell types, both their identity and developmental trajectories are organized by cell class.

### Pan-excitatory neuron upregulation of genes encoding potassium channel subunits

The strong overlap in TDGs and the shared developmental trajectories of those TDGs across excitatory neuron subtypes suggests some aspects of adolescent maturation in the OFC are regulated by a pan-excitatory neuron developmental program. To identify genes associated with this program, we identified TDGs that are significantly temporally dynamic in at least 3 excitatory neuron subtypes and have a median trajectory correlation of at least r = 0.75 across those subtypes. This produced a set of 72 TDGs, of which 65 were shared exclusively between excitatory neuron subtypes (Fig. 3D).

In this set, we observed that multiple genes encoding potassium channel subunits, including *Kcnn2, Kcnab1,* and *Kcnc2* were rising across multiple excitatory neuron subtypes (Fig. 3E). *Kcnn2*, a calcium-activated potassium channel, rises across seven of the ten excitatory subtypes (median cross-subtype r = 0.81); *Kcnab1*, a cytoplasmic modulator of voltage-gated potassium channels, across four (r = 0.87); and *Kcnc2*, which encodes a voltage-gated potassium channel subunit, across four (r = 0.79). This suggests that excitatory neurons undergo a shared upregulation of genes that regulate hyperpolarization.

### Gene regulatory network inference identifies key regulators of adolescence-associated transcriptional changes

Having identified genes whose expression changes across adolescence, we next wanted to characterize the regulatory mechanisms underlying these transcriptional changes. To do this, we inferred gene regulatory networks with pySCENIC^32,33^ in each of the 19 cell types eligible for differential expression analysis, using a combined set of TDGs, all genes encoding transcription factors, and the top 3,000 HVGs. We generated a custom cisTarget database for the rat genome by computing motif rankings over GRCr8 transcription start site windows (−2 kb to +500 bp) for 7,474 position weight matrices drawn from CIS-BP build 3.10, HOCOMOCO v14 CORE and JASPAR^34–36^. This yielded 4,094 regulons spanning 556 distinct transcription factors (TFs), and regulon activity was scored per nucleus with AUCell across all 172,476 nuclei in the dataset. For all downstream analysis we restricted the regulon set to those in which the expression of the TF is detected in at least 1% of cells in the corresponding type, retaining 2,024 regulons under 331 unique TFs.

Within this set the number of regulons per cell type varies from 65 in microglia to 132 in L6 IT Sulf1 neurons (Supplementary Fig. 4A). At the level of TF identity, regulons appeared widely distributed across cell types, with 244 of 331 TFs (74%) having a regulon in two or more cell types. In contrast, the target gene set associated with each regulon has significant cell type specificity: across the 10,171 pairs of same-factor regulons in different cell types, the median Jaccard index between target sets is 0, with 57% of pairs sharing no target genes and 87% falling below 0.05 (Fig. 4A). This indicates that gene expression in the OFC across the adolescence window is regulated by a common set of transcriptional regulators, with cell type specificity arising at the level of the genes targeted by those regulators.

**Figure 4.**
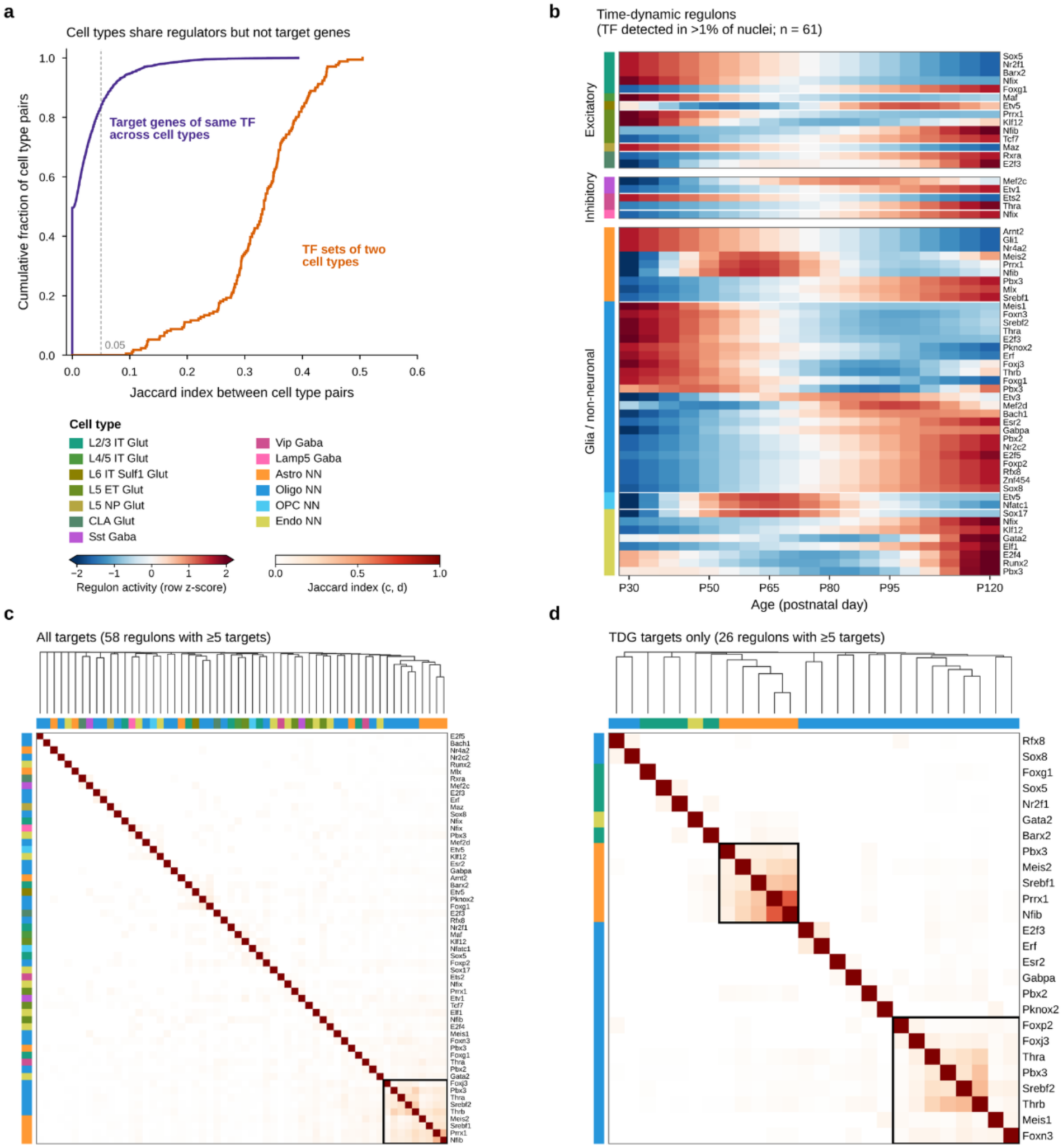
Gene regulatory network inference identifies key regulators of adolescence associated transcriptional changes. a) Cumulative distributions of Jaccard indices between cell type pairs, comparing overlap between transcription factors vs their target gene sets between cell types. Indigo: target-gene sets of regulons sharing the same TF in two cell types. Orange: sets of TFs with a regulon in each of two cell types. b) Smoothed AUCell activity (GAM fit, row z-score) for the 61 time-dynamic regulons whose TF is detected in >1 % of nuclei of that cell type. c, d) Pairwise Jaccard index between target sets of dynamic regulons with ≥5 targets, pooled across cell types. Rows and columns are ordered by average-linkage clustering on 1 — Jaccard. c) all pySCENIC targets (58 regulons). d) targets restricted to dynamic genes of the same cell type (26 regulons). Outlined blocks mark the clusters discussed in the text.

To identify regulons whose activity changes across adolescence, we applied the same generalized additive model (GAM) framework used for gene expression to regulon activity scores. For each cell type, AUCell regulon activity was averaged across cells within each animal to generate pseudobulk activity profiles, and performed the regression under both the sex agnostic and sex difference models. This analysis identified 61 temporally dynamic regulons under 50 unique TFs, with no regulons showing significant sex differences (Fig. 4B). Time-dynamic regulons were concentrated in oligodendrocytes (23 of 61 regulons), followed by astrocytes (9), endothelial cells (8) and L2/3 IT neurons (5); the remaining 16 were distributed across nine other cell types (L5 ET, 4; CLA, OPC, Sst and Vip, 2 each; L4/5 IT, L5 NP, L6 IT Sulf1 and Lamp5, 1 each). Most time-dynamic regulons changed monotonically, with 49 of 61 (80%) reaching their peak smoothed activity at either P30 or P120.

We next asked whether time-dynamic regulons share target genes, either within or across cell types. Restricting to dynamic regulons in containing at least 5 target genes, we computed pairwise Jaccard indices between their target sets and performed hierarchical clustering (Fig. 4C). Consistent with the cell type specificity of target sets described above, most dynamic regulons shared few targets, and nearly half (26 of 58) did not cluster with any other regulon. We did, however, identify one cluster which included 9 regulons with significant target set overlap: this set included five oligodendrocyte regulons (*Thra, Thrb, Srebf2, Pbx3, Foxj3*) and four astrocyte regulons (*Meis2, Srebf1, Prrx1, Nfib*), suggesting that some aspects of gene regulation in these two cell types occurs through shared mechanisms. To further characterize the genes that were driving this regulatory overlap, we repeated our clustering analysis with each the target set of each regulon restricted to genes that were temporally dynamic in the corresponding cell type (Fig. 4D). In this analysis, the original cluster became separated into two cell type specific clusters: an oligodendrocyte cluster (*Thra, Thrb, Srebf2, Pbx3, Foxj3, Foxp2, Meis1, Foxn3*) and an astrocyte cluster (*Meis2, Srebf1, Prrx1, Nfib, Pbx3*). Together, these results indicate that oligodendrocytes and astrocytes share a component of their transcriptional regulatory programs, though this overlap is driven by genes whose expression does not change across adolescence.

## Discussion

Here we present a single-nucleus RNA-seq atlas of the rat OFC across adolescence and into early adulthood. Across 19 cell types we identified 3,101 TDGs, the majority of which were dynamic in only one cell type and displayed temporal changes in gene expression that followed a linear trajectory. Where TDGs co-occurred in more than one cell type, this co-occurrence was regulated by cell class; majority of TDG sharing takes place between excitatory neuron subtypes, where we identified the shared rise of genes encoding potassium channel subunits. The broadest transcriptomic transitions are found in L2/3 IT neurons and oligodendrocytes; in L2/3 IT neurons, rising genes are enriched for synaptic, and particularly presynaptic, annotation, while mature oligodendrocytes displayed a downregulation in lipid-synthesis genes paired with an upregulation of genes encoding adhesion proteins and negative regulators of growth signalling rise. Finally, our gene regulatory network inference identified a set of age-dynamic regulons, predominantly found in oligodendrocytes.

Cortical projection neurons display subtype specificity in their maturation timing and projection targets, which may provide an explanation for the broad transcriptional changes observed in L2/3 IT neurons that were not observed in other excitatory subtypes. In the human prefrontal cortex, excitatory projection neurons reach an adult-like transcriptional state in an inside-out fashion^37^. The protracted maturation sequence of L2/3 IT neurons may therefore align more closely with the temporal window profiled in this study, while deeper layer subtypes may undergo transcriptomic maturation at earlier developmental timepoints. In addition, differences in connectivity between superficial and deep layer projection neuron subtypes may contribute to the large TDG set in L2/3 IT neurons. While comparisons of projection targets across cortical layers are limited for the OFC, evidence from the nearby medial prefrontal cortex (mPFC) in rodents shows that cortical L2 is the principal site of reciprocal connectivity with the basolateral amygdala (BLA)^38^. In addition, single-neuron reconstruction of 15 L2/3 neurons in the mouse OFC found that the majority of these neurons project to either the striatum or other cortical regions^39^. Connectivity between the OFC, BLA, and ventral striatum (VS) regulate aspects of probabilistic reversal learning, a behavior predominantly regulated by the OFC on which rats display improvements in performance over the course of adolescence^16,40^. Together, this suggests that L2/3 IT neurons may have a unique functional role in regulating aspects of complex cognition, which may contribute to the broad transcriptional changes, particularly in genes that encode presynaptic proteins, which we observed in this study.

In addition to L2/3 neurons, we find significant transcriptomic remodelling taking place in oligodendrocytes. In this cell type, we identify a downregulation of lipid synthesis genes and an upregulation of genes encoding adhesion proteins, consistent with a transition from myelin synthesis to myelin stabilization. White matter remodelling is a key anatomical feature associated with adolescence in the PFC^41^, which is consistent with oligodendrocytes, as the myelinating cell type of the central nervous system, showing significant transcriptomic changes during this developmental period. In addition, failure to appropriately downregulate the rate of myelin synthesis results in both neurological and behavioral phenotypes^42,43^. This suggests that the appropriately timed transition from developing to mature myelin is critical to the function of the brain, a process that this data nominates as a major feature of adolescent maturation.

Of the 61 dynamic regulons, 23 were found in oligodendrocytes. Several oligodendrocyte regulons have established postnatal roles in the lineage. For example, thyroid hormone acting through TRα1 sets the timing of OPC cell-cycle exit and differentiation^44^. We find that regulons associated with thyroid hormone receptor genes *Thra* and *Thrb* to decline in activity as animals age, consistent with a decreasing thyroid hormone responsive program as the population matures. In addition, the regulon associated with *Srebf2*, the canonical master regulator of the cholesterol synthesis pathway^45^, also declines in activity over time. Our data also identifies novel candidate regulators of adolescent maturation in oligodendrocytes: *Foxj3, Foxn3, Meis1*, and *Foxp2*, which to our knowledge, have no characterized role in oligodendrocytes, though our gene regulatory network inference finds their regulon activity to change significantly over time. In addition, we find that the activity of the *Pbx3* regulon increases in oligodendrocytes over time; *Pbx3* is more commonly associated with OPC maturation during early postnatal development^46^, with our data suggesting an additional role for it in oligodendrocytes during later developmental stages.

## Methods

### Brain sample collection

Orbitofrontal cortex (OFC) tissue was collected from male and female rats across six postnatal ages that spanned childhood, adolescence, and early adulthood: P30, P50, P65, P80, P95, and P120. Rats were bred in house and weaned at P21. Rats were housed under standard laboratory conditions with a same sex conspecific that was not a sibling and had ad libitum access to food and water throughout their lifespan. At P30, P50, P65, P80, P95, or P120 rats were briefly anesthetized with isoflurane and euthanized by rapid decapitation. Brains were extracted and placed into ice-cold saline. OFC tissue was collected from 1 mm coronal sections and immediately placed into dry ice. Tissue was stored at −80 °C until nuclei were isolated.

### Nuclei isolation

Nuclei were isolated from frozen rodent brain tissue using a detergent-based lysis approach followed by fixation. All steps were performed on ice or at 4°C, with centrifuges and buffers pre-cooled. Frozen tissue was kept on dry ice and transferred into a 1.5 ml LoBind tube containing 50 μl of lysis buffer (0.1x PBS, 3 mM MgCl₂, 0.08% BSA, 0.025% Igepal, 1% DEPC added immediately before use, in nuclease-free water). Tissue was dissociated with ∼20 strokes of a disposable pestle, after which 450 μl of lysis buffer was added and the sample was mixed by pipetting 10 times. 500 μl of stabilization buffer (1.9x PBS, 3 mM MgCl₂, 0.08% BSA, 1% DEPC added immediately before use, in nuclease-free water) was then added and mixed by pipetting 5 times. The homogenate was passed through a 20 μm filter into a fresh 1.5 mL LoBind tube. Nuclei were pelleted by centrifugation at 500 × g for 5 minutes at 4°C, washed once with 1 ml 1x PBS under the same conditions, and resuspended in 150 μl 1x PBS. Nuclei were fixed by slowly adding 600 μl of fixation buffer (ScaleBio fixation reagent containing 2 mg DSP dissolved in 50 μl DMSO, 2 ml 100% methanol, and 20 μl DEPC added immediately before use), mixing gently by pipetting three times, and incubating on ice for 15 minutes. Nuclei were then washed by slowly adding 750 μl ScaleBio wash buffer and centrifuging at 500 × g for 5 minutes, followed by a second wash with 1000 μl ScaleBio wash buffer. After removing the supernatant, nuclei were left in 50-100 μl of residual buffer. Following fixation, nuclei were stored at -80°C prior to sequencing library preparation.

### Single-nucleus RNA-seq (snRNA-seq)

Following nuclei isolation, snRNA-seq libraries were prepared using the ScaleBio Single Cell RNA Sequencing Kit v1.0 (Scale Biosciences) according to the manufacturer’s protocol. Samples were processed across three libraries, with the following grouping: 1) all P30, P95, and P120 samples; 2) all P65 samples; 3) all P50 and P80 samples. The workflow employs a three-level combinatorial indexing strategy performed entirely within fixed cells as the reaction compartment. Briefly, nuclei were distributed across a 96-well RT Barcode Plate for indexed reverse transcription, pooled, and redistributed across a 384-well Ligation Barcode Plate for addition of indexed ligation adaptors. After a second pooling step, nuclei were distributed into a 96-well Final Distribution Plate, followed by second strand synthesis, nuclei lysis, tagmentation, and indexed PCR amplification. Libraries were purified by two rounds of SPRIselect bead cleanup (0.8x) and assessed for quality and fragment size using an Agilent TapeStation D1000 screentape. Library concentration was determined by qPCR prior to sequencing. Libraries were sequenced on an Illumina NovaSeqX instrument at PE150 to a target depth of 20,000 reads per nucleus.

### Data processing and quality control

Single-nucleus RNA sequencing libraries were processed using the ScaleRNA nextflow pipeline v2.1 (https://github.com/ScaleBio/ScaleRna) against the rat reference genome GRCr8^47^. Per-sample quality control was performed by retaining singlets identified by scDblFinder^48^ that passed the following thresholds: mitochondrial gene fraction < 2%, ribosomal gene fraction < 1%, UMI count between 500 and the per-sample 97.5th percentile, and gene count between 200 and the per-sample 97.5th percentile. One P120 female sample was removed from the dataset on the basis of poor QC values and inability to resolve cell type clusters in preliminary dimensionality reduction, clustering, and UMAP visualization. After per-sample filtering, 191,017 cells from 27 samples were retained. Ambient RNA contamination was estimated with DecontX^49^, and cells with estimated contamination > 35% were excluded. After performing preliminary dimensionality reduction, clustering, and UMAP visualization, two clusters were excluded from downstream analysis: one expressed markers for striatum (such as *Drd1*) and was interpreted to be a dissection artifact, while the other expressed a mixture of neuronal and non-neuronal marker genes and displayed borderline QC values, and was interpreted to be a collection of low-quality cells. After all filtering, the final dataset contains 176,565 cells.

### Data normalization, dimensionality reduction, and clustering

Normalization, dimensionality reduction, and clustering were performed using Seurat v5 functions^50^. Filtered gene expression matrices were normalized using SCTransform, after which data underwent dimensionality reduction using Principal Component Analysis (PCA). Data then underwent sample-level integration by Harmony^51^ using the top 35 principal components. A nearest-neighbour graph was constructed based on the Harmony adjusted PCA loadings, followed by unsupervised clustering using the Leiden algorithm. Uniform Manifold Approximation and Projection (UMAP) was used to visualize transcriptional relationships among nuclei.

### Cell type annotation

Preliminary annotations were generated using MapMyCells^20^ (correlation method, mouse whole brain 10x snRNA-seq reference atlas) using a per-cell counts matrix containing the 5000 most highly variable genes (HVGs). HVGs with missing Entrez gene symbols were omitted, producing a final set of 4659 genes. Excitatory, inhibitory, and non-neuronal (glial) populations were isolated from the normalized and clustered Seurat object by first assigning each Louvain cluster a provisional identity corresponding to its most abundant MapMyCells subclass label.

Within each subset, dimensionality reduction, clustering, and UMAP visualization were performed as described above. For each cell class, sub-cluster identities were annotated by comparing the proportion of MapMyCells subclass labels within each cluster and to canonical marker gene expression (e.g., layer markers *Cux2, Rorb, Foxp2, Tle4* for excitatory neurons; *Pvalb, Sst, Vip, Lamp5* for inhibitory neurons; *Cldn11, Gja1, Pdgfra, Ctss, Flt1* for glia). For inhibitory and glial subsets, cluster identity, MapMyCells annotation, and marker gene expression were highly concordant, therefore cluster identities were manually assigned based on the most abundant MapMyCells subclass assignment per cluster. For the excitatory subset, agreement between cluster identity, MapMyCells annotation, and marker gene expression were concordant in all clusters except a select number of IT neuron subtypes. For concordant clusters, annotations were assigned as for inhibitory neurons and glia. For non-concordant clusters, annotations were manually assigned based on the expression of marker genes: *Cux2+ Rorb+* → L4 IT Glut, *Cux2- Rorb+* → L4/5 IT Glut, *Rorb+ Deptor+* → L5 IT Glut, *Rxfp1+* → L6 IT Rxfp1 Glut, *Sulf1+* → L6 IT Sulf1 Glut. Resulting subclass labels were transferred back to the full integrated dataset by matching cell barcodes.

### Pseudobulk aggregation and selection of clusters for downstream analysis

Raw RNA counts were summed within each sample by cell type combination using Seurat v5 functions and rounded to integers, yielding one pseudobulk profile per animal per cell type. Clusters were carried forward to differential expression only if they recovered at least 50 nuclei in a majority of animals (≥14 of 27) to ensure even and sufficiently deep coverage. This yielded 19 clusters: ten glutamatergic subtypes (L2/3 IT, L4 IT, L4/5 IT, L5 IT, L6 IT, L5 ET, L5 NP, L6 CT, and CLA Glut), four GABAergic subtypes (Pvalb, Sst, Vip, Lamp5), and five non-neuronal populations (Astro, Microglia, Oligo, OPC, Endo). All 27 animals contributed to every retained cluster.

### Trajectory modeling and dynamic gene selection

Each cluster was normalized independently. Lowly expressed genes (defined as failing to achieve a CPM ≥ 10 in at least three samples and/or having < 15 total counts summed across all samples) were removed, library sizes were rescaled by TMM factors, and counts were converted to log2 counts per million (logCPM). The resulting per-cluster gene by sample matrices, retaining between 2,945 (Microglia) and 16,927 (L2/3 IT Glut) genes, were the input to all model fitting.

Developmental expression trajectories were modeled per gene and per cluster with penalized generalized additive models^52^. Age was treated as a continuous predictor with a basis dimension of k = 4; sex was treated as an ordered factor with male as the reference level, and sequencing library was included as a fixed effect to absorb batch effects. Two nested models were fit for each gene: a shared-trajectory model (expression ∼ s(age, k = 4) + sex + library), and a sex-difference model adding a difference smooth, (expression ∼ s(age, k = 4) + s(age, k = 4, by = sex) + sex + library). Approximate p-values for each smooth term were extracted and adjusted for multiple testing within each cluster using the Benjamini–Hochberg procedure. Relative support for the two models was summarized by ΔAIC, with the sex-difference model preferred at ΔAIC ≥ 2. A gene was called time-dynamic if the smooth term of the time-only model reached BH-adjusted p ≤ 0.05 within that cluster, and time×sex-dynamic if the sex-difference smooth of the interaction model (s(age) + s(age, by = sex) + sex + library) reached BH-adjusted p ≤ 0.05 within that cluster, with genes meeting either criterion retained as DEGs.

For each dynamic gene, both models were refit and fitted smooths extracted with on a 91-point grid spanning P30–P120 at one-day resolution, giving centered partial effects with standard errors and confidence intervals for the pooled trajectory, the male reference trajectory, and the female-minus-male difference trajectory. Peak timing and dynamic range were computed on this full-resolution grid; the stored trajectory tables were downsampled to five-day steps and, for matrix-format outputs, to the six sampled ages, with female curves reconstructed as the sum of the male reference and difference smooths.

### Trajectory clustering

Each gene by cell type pair was summarized as a 12-value temporal profile (6 ages × 2 sexes: P30, P50, P65, P80, P95, P120 for males and females), using GAM smooth estimates from the sex-interaction model evaluated at the six sampled ages, with the male profile taken as the shared time smooth and the female profile as the shared time smooth plus the sex-difference smooth. Genes were clustered once with all cell types pooled into a single dendrogram, so a gene may enter multiple times if it is a dynamic gene in multiple cell types. Pairwise Spearman correlations between the 12-point profiles were computed, converted to a distance as d = 1 − ρ, and clustered by hierarchical clustering. Modules were then defined with the hybrid dynamic tree cut, supplying the full distance matrix. The cut was repeated over a range of minimum cluster size values (30, 40, 50, 100, 200). Modules as defined at k = 30 appeared to be most coherent with the observed gene expression trends, and so were used for downstream analysis.

### Trajectory type enrichment analysis

To ask whether trajectories were over- or under-represented in individual cell types, the trajectory assignments were tabulated as a cell type by trajectory contingency table. Under the null hypothesis that cell type and module assignment are independent, the expected count for each cell type by trajectory combination is ((TDGs in cell type across all trajectories)(TDGs in trajectory across all cell types) /(total TDGs across all cell type x trajectory combinations). Each cell type by trajectory combination was tested with a two-sided Fisher exact test on the 2 x 2 table contrasting that cell type’s entries in that trajectory against all remaining entries, and p-values were BH adjusted. Cell type by trajectory combinations were called as significantly enriched at FDR < 0.05.

### Gene Ontology enrichment analysis

Over-representation analysis was run separately for each of the 11 co-expression modules recovered from the GAM-estimated logCPM matrix at k = 30; the unassigned group (module 0, 26 gene–cell type entries) was excluded. Because module members are gene by cell type entries, two nested gene sets were defined per module: 1) an “All” set, comprising the union of distinct gene symbols assigned to that module in any cell type, and 2) one cell type-specific set per cell type, comprising only the genes assigned to that module within that cell type. To avoid unstable enrichment from very small sets, a set was tested only if it contained ≥ 20 genes.

To improve enrichment coverage, rat gene symbols were mapped to mouse orthologs, and enrichment was performed in the mouse annotation space. Genes lacking a one-to-one ortholog or an Entrez ID were excluded from both the test set and the background. The background used for enrichment included genes which passed the expression filtering used upstream of dynamic gene testing; for the “All” sets, this included significantly expressed genes across all cell types, and for cell type specific sets this only included significantly expressed genes for that cell type. Universes were passed through the identical ortholog and Entrez conversion pipeline as the test genes, yielding ∼12,065 GO-annotated background genes for the pooled analyses.

GO over-representation was tested with clusterProfiler::enrichGO(), with Biological Process, Cellular Component, and Molecular Function terms tested jointly in a single hypergeometric analysis. Package defaults were used for term-size limits (10-500 annotated genes per term after restriction to the universe) and for significance thresholds (p < 0.05, Benjamini–Hochberg FDR < 0.05, and q-value < 0.2); p-values were adjusted by the Benjamini–Hochberg method across all terms tested within a given set. Significant term lists were pruned with clusterProfiler::simplify() using GO semantic similarity. Enriched genes were reported as mouse gene symbols.

For enrichment performed using the SynGO database, rat genes were mapped to human orthologs. The background was the L2/3 tested gene universe (16,927 rat genes), which maps to 11,209 unique human symbols; T1 and T5 contributed 396 and 33 mapped genes respectively.

Over-representation analysis used SynGO release 1.3 (303 terms: 207 biological process, 96 cellular component; 1,789 annotated genes) with clusterProfiler::enricher. Biological process and cellular component terms were tested as separate Benjamini-Hochberg families. Terms were required to have >=10 background genes and modules >=20 mapped genes to be tested. pvalueCutoff was set to 1 so that null results are reported. Terms were called significant at FDR < 0.05.

### Myelin lineage sub-clustering and MOL-specific analysis

Cells carrying an Oligo NN or OPC NN cell type annotation were extracted from the full Seurat object, after which myelin lineage cells underwent data normalization, PCA, clustering, and UMAP visualization using Seurat v5 functions as described above. Cells were assigned a myelin lineage subtype based on their original MapMyCells assignment as the supertype level. Cells with non-myelin lineage assignments were excluded from downstream analysis. Counts from cells with an MOL NN annotation were aggregated to generate a mature oligodendrocyte specific pseudobulk profile, after which temporally dynamic gene calling by GAM, trajectory clustering, and within-cluster GO enrichment was performed as described above. Cell type composition analysis was performed by calculating the proportion of immature myelin cells (COP + NFOL + MFOL) out of total myelinating cells (COP + NFOL + MFOL + MOL) at each profiled timepoint.

### Comparison of temporal dynamics and expression breadth

A gene’s dynamic breadth was defined as the number of cell types in which it was independently called as temporally dynamic, and its expression breadth was defined as the number of cell types in which it passes the expression filters used for dynamic gene testing (described above); expression breadth was tabulated for every gene together with the cell types contributing each call. To ask whether cell type restricted dynamics simply reflect cell type restricted expression, genes were split into three groups: dynamic in two or more cell types, dynamic in exactly one, and expressed but never dynamic. These groups were compared on the cumulative fraction of genes expressed in at least k of the 19 cell types.

### Cross-cell type dynamic gene overlap quantification

Pairwise sharing was quantified over all 153 pairs of the 18 cell types with dynamic calls. For each pair the universe was the intersection of the two cell types’ expressed genes, each cell type’s dynamic set was restricted to that universe, and the expected number of shared genes was taken as the product of the two restricted set sizes divided by the universe size. Enrichment is the observed shared count divided by this expectation.

### Cross-cell type trajectory correlation analysis

For the genes shared by two or more cell types, trajectory agreement was then measured per gene and per cell type pair: for every pair in which the gene passed the dynamic threshold in both cell types, its per-animal pseudobulk log2 CPM profiles over the 27 animals were correlated (Spearman), giving 1,857 gene x pair observations over 101 pairs. Summaries provided in the text are medians over these gene x pair observations.

### Identification of shared excitatory neuron program

The shared excitatory programme was defined by intersecting the two criteria over the ten excitatory subtypes: a gene must be dynamic in at least three of them and must have a median correlation of at least r = 0.75 across its excitatory x excitatory pairs, which yields 72 genes (47 rising, 25 falling). Direction was assigned as the sign of the net change of the fitted age smooth from P30 to P120, averaged over the subtypes in which the gene is dynamic.

### Construction of rat cisTarget motif-ranking database

Because no cisTarget resource is distributed for the rat, we built a custom motif collection, motif-to-transcription-factor (TF) annotation and gene-by-motif ranking database for *R. norvegicus* (GRCr8). The candidate regulator universe was the 1,561 rat TFs annotated in AnimalTFDB v4.0^53^. Position frequency matrices were assembled from three sources: CIS-BP v3.10^34^ for *R. norvegicus*, taking all motifs for TFs with directly determined binding specificities or specificities inferred by DNA-binding-domain identity, and substituting the current JASPAR version for any CIS-BP entry of JASPAR provenance; the human and mouse profiles of JASPAR 2026 CORE vertebrates^35^; and the human and mouse profiles of HOCOMOCO v14 CORE^36^. Redundant motifs were not collapsed across databases, so a single TF may carry several motifs. The final annotation comprised 75,120 motif-TF pairs spanning 7,474 unique motifs and 983 rat TFs (63% of the AnimalTFDB rat TF set), each converted to Cluster-Buster format with position probabilities scaled to 100. TSS-centred, strand-aware promoter windows were then defined for all 43,360 GRCr8 genes, taking the TSS as the gene start on the + strand and the gene end on the − strand and the search space as 2 kb upstream to 500 bp downstream of the TSS. Promoter sequences were extracted from the GRCr8 primary assembly and scored against all 7,474 motifs with Cluster-Buster to produce the gene-by-motif ranking database.

### Regulon inference and activity scoring

pySCENIC was run independently within each cell-type cluster of the Harmony-integrated Seurat object. Clusters with fewer than 200 nuclei were excluded, leaving 19 clusters. For each cluster the input matrix held log-normalized RNA expression values over a fixed gene universe defined as the union of the top 3,000 highly variable genes in each cell type, all expressed TFs, and the genes called time-dynamic in that cluster by the pseudobulk GAM analysis.

Regulons were inferred with pySCENIC v0.12.1^32,33^. TF-target co-expression modules were inferred with GRNBoost2, restricting candidate regulators to the 983 rat TFs represented in the motif annotation, and pruned against the cisTarget database. For each TF the regulon was defined as the target-gene set of the enriched motif with the highest Normalized Enrichment Score (NES). Per-nucleus regulon activity was scored with AUCell.

### Identification of temporally dynamic regulons

For each regulon, AUCell scores were averaged across all cells from the same animal to generate pseudobulk profiles. Animals contributing fewer than 50 cells to a cell type were excluded. Mean activity was then modelled with generalized additive models using the same specification as the gene-level analysis (sex agnostic model: activity ∼ s(age, k = 4) + sex + library; sex specific model: activity ∼ s(age, k = 4) + s(age, k = 4, by = sex) + sex + library, with sex coded as an ordered factor). P values for the age smooth and the sex-difference smooth were BH-adjusted within each cell type and database. Regulons with an adjusted P ≤ 0.05 for either term were called dynamic. For each dynamic regulon, the fitted smooth was evaluated at 1-day resolution from P30 to P120. To keep only regulons whose TF is plausibly active, we required the TF to be detected (non-zero normalized expression) in more than 1% of that cell type’s cells. Regulons that failed to meet this threshold were excluded from downstream interpretation.

### Overlap of dynamic regulon target sets

To ask whether temporally dynamic regulons share downstream programs, each regulon was represented in two ways. (i) All targets: the full pySCENIC target set. (ii) TDG targets: the same set restricted to temporally dynamic genes (TDGs), meaning genes called dynamic by the gene-level GAM in the same cell type. Regulons with fewer than five targets in the representation being analysed were excluded.

The retained regulons from all cell types were pooled, with each one labelled by its cell type, so that the same TF in two cell types counted as two separate regulons. For every pair, overlap was measured as the Jaccard index (|A ∩ B| / |A ∪ B|). Regulons were clustered by average-linkage hierarchical clustering on 1 − Jaccard. The number of clusters was chosen as the k (from 2 to n − 1, where n is the number of regulons) that maximized mean silhouette width.

