## Supplementary Figures for "Molecular transitions across adolescence in the rat orbitofrontal cortex"

### Supplemental Figures

**a**

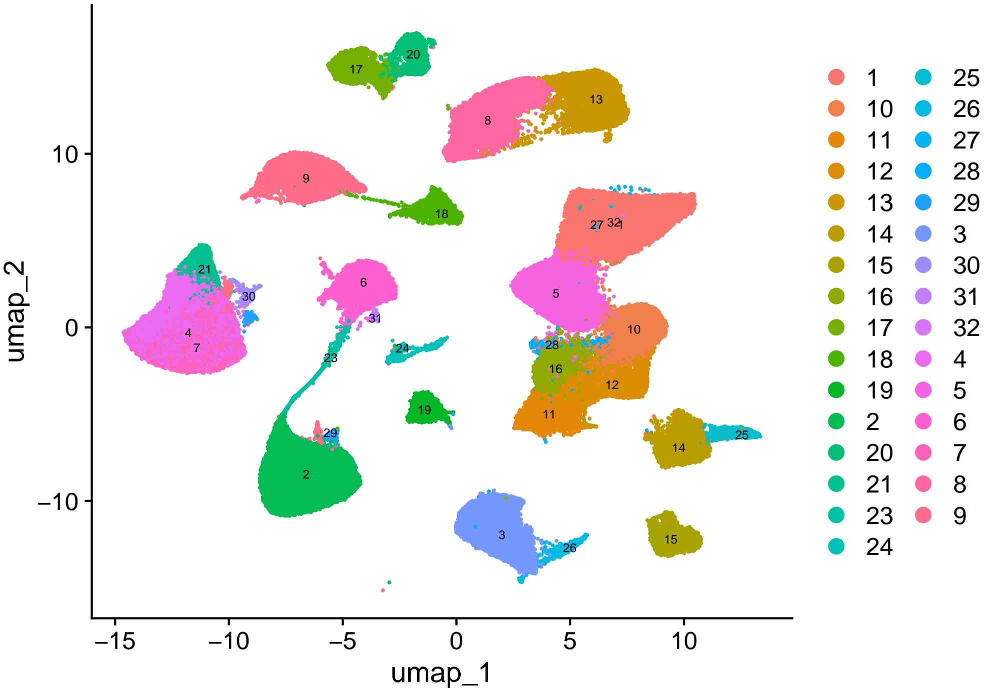

umap_2
10
0
−10
umap_1
−15
−10
−5
0
5
10
17
20
8
13
9
18
27
32
1
21
30
4
7
6
31
23
24
5
10
28
16
12
11
19
29
2
14
25
3
26
15
Legend:
1
2
20
21
23
24
25
26
27
28
29
3
30
31
32
4
5
6
7
8
9

**b**

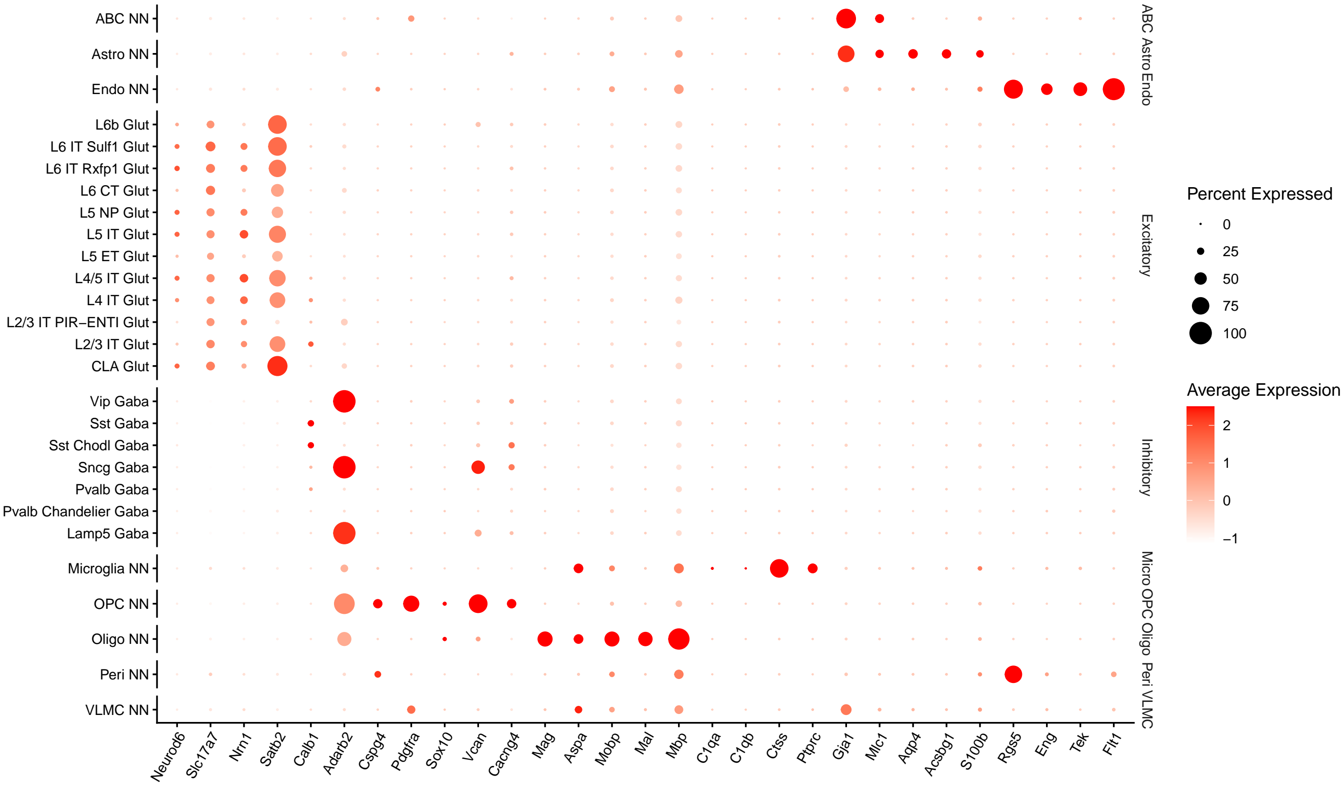

ABC NN
Astro NN
Endo NN
L6b Glut
L6 IT Sulf1 Glut
L6 IT Rxfp1 Glut
L6 CT Glut
L5 NP Glut
L5 IT Glut
L5 ET Glut
L4/5 IT Glut
L4 IT Glut
L2/3 IT PIR−ENTI Glut
L2/3 IT Glut
CLA Glut
Vip Gaba
Sst Gaba
Sst Chodl Gaba
Sncg Gaba
Pvalb Gaba
Pvalb Chandelier Gaba
Lamp5 Gaba
Microglia NN
OPC NN
Oligo NN
Peri NN
VLMC NN
ABC
Astro
Endo
Excitatory
Inhibitory
Micro
OPC
Oligo
Peri
VLMC
Neurod6
Slc17a7
Nrn1
Satb2
Calb1
Adarb2
Cspg4
Pdgfra
Sox10
Vcan
Cacng4
Mag
Aspa
Mobp
Mal
Mbp
C1qa
C1qb
Ctss
Ptprc
Gja1
Mlc1
Aqp4
Acsbg1
S100b
Rgs5
Eng
Tek
Flt1
Percent Expressed
0
25
50
75
100
Average Expression
2
1
0
−1

**c**

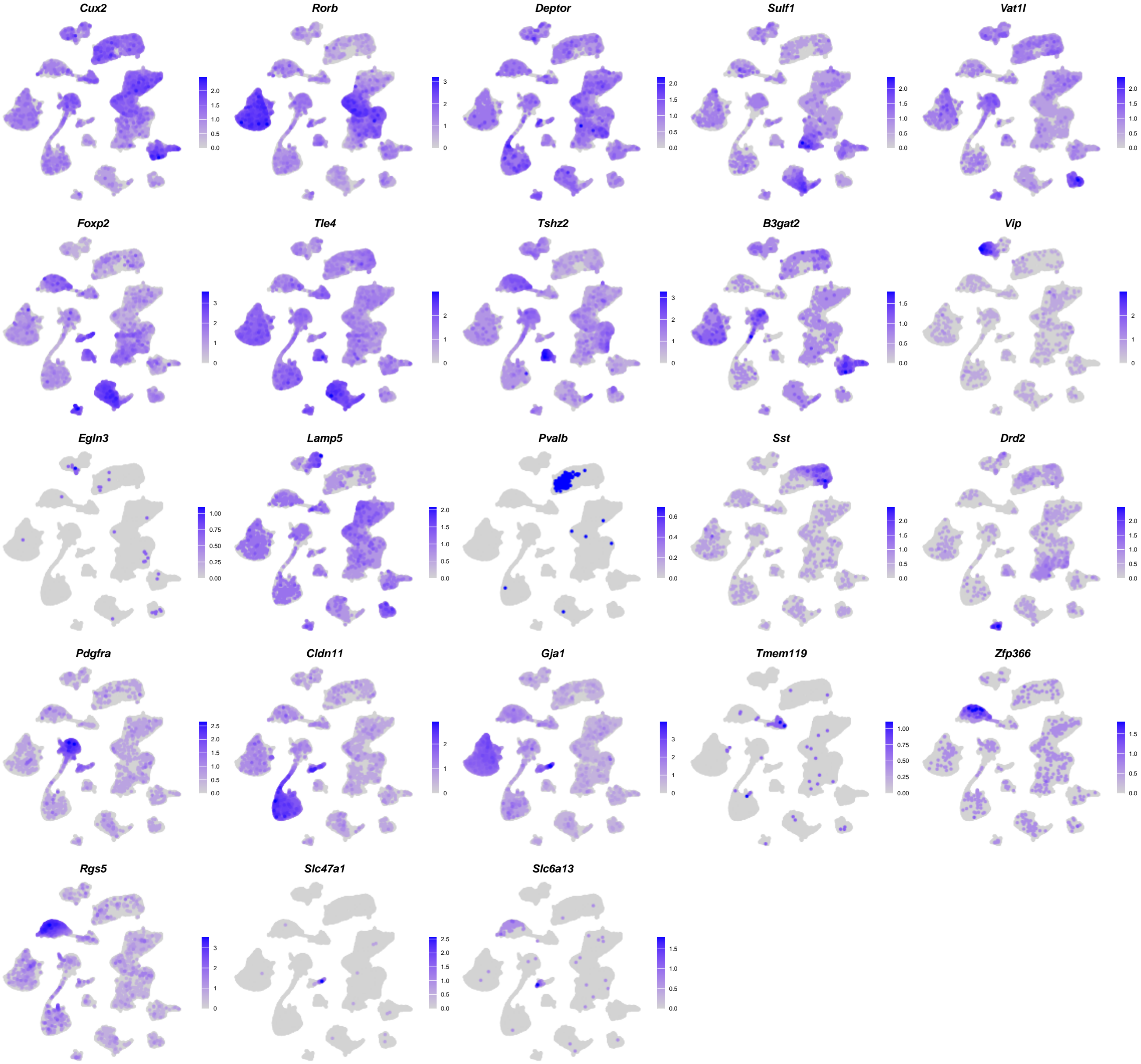

Cux2
2.0
1.5
1.0
0.5
0.0
Rorb
3
2
1
0
Deptor
2.0
1.5
1.0
0.5
0.0
Sulf1
2.0
1.5
1.0
0.5
0.0
Vat1l
2.0
1.5
1.0
0.5
0.0
Foxp2
3
2
1
0
Tle4
2
1
0
Tshz2
3
2
1
0
B3gat2
1.5
1.0
0.5
0.0
Vip
2
1
0
Egln3
1.00
0.75
0.50
0.25
0.00
Lamp5
2.0
1.5
1.0
0.5
0.0
Pvalb
0.6
0.4
0.2
0.0
Sst
2.0
1.5
1.0
0.5
0.0
Drd2
2.0
1.5
1.0
0.5
0.0
Pdgfra
2.5
2.0
1.5
1.0
0.5
0.0
Cldn11
2
1
0
Gja1
3
2
1
0
Tmem119
1.00
0.75
0.50
0.25
0.00
Zfp366
1.5
1.0
0.5
0.0
Rgs5
3
2
1
0
Slc47a1
2.5
2.0
1.5
1.0
0.5
0.0
Slc6a13
1.5
1.0
0.5
0.0

**d**

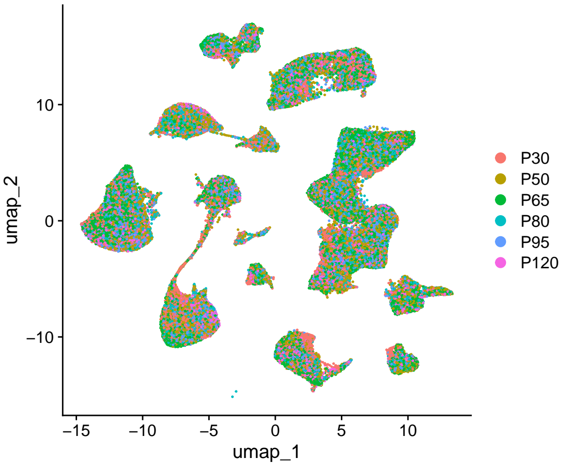

umap_2
10
0
−10
−15
−10
−5
0
5
10
umap_1
P30
P50
P65
P80
P95
P120

**e**

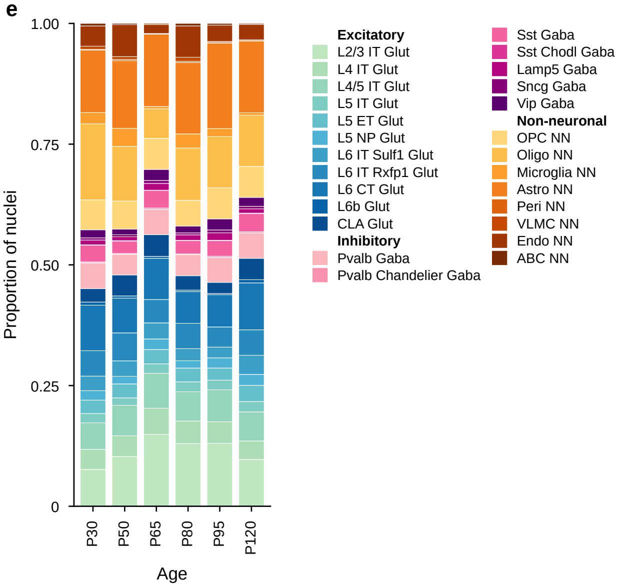

Proportion of nuclei
1.00
0.75
0.50
0.25
0
P30
P50
P65
P80
P95
P120
Age
Excitatory
L2/3 IT Glut
L4 IT Glut
L4/5 IT Glut
L5 IT Glut
L5 ET Glut
L5 NP Glut
L6 IT Sulf1 Glut
L6 IT Rxfp1 Glut
L6 CT Glut
L6b Glut
CLA Glut
Inhibitory
Pvalb Gaba
Pvalb Chandelier Gaba
Sst Gaba
Sst Chodl Gaba
Lamp5 Gaba
Sncg Gaba
Vip Gaba
Non-neuronal
OPC NN
Oligo NN
Microglia NN
Astro NN
Peri NN
VLMC NN
Endo NN
ABC NN

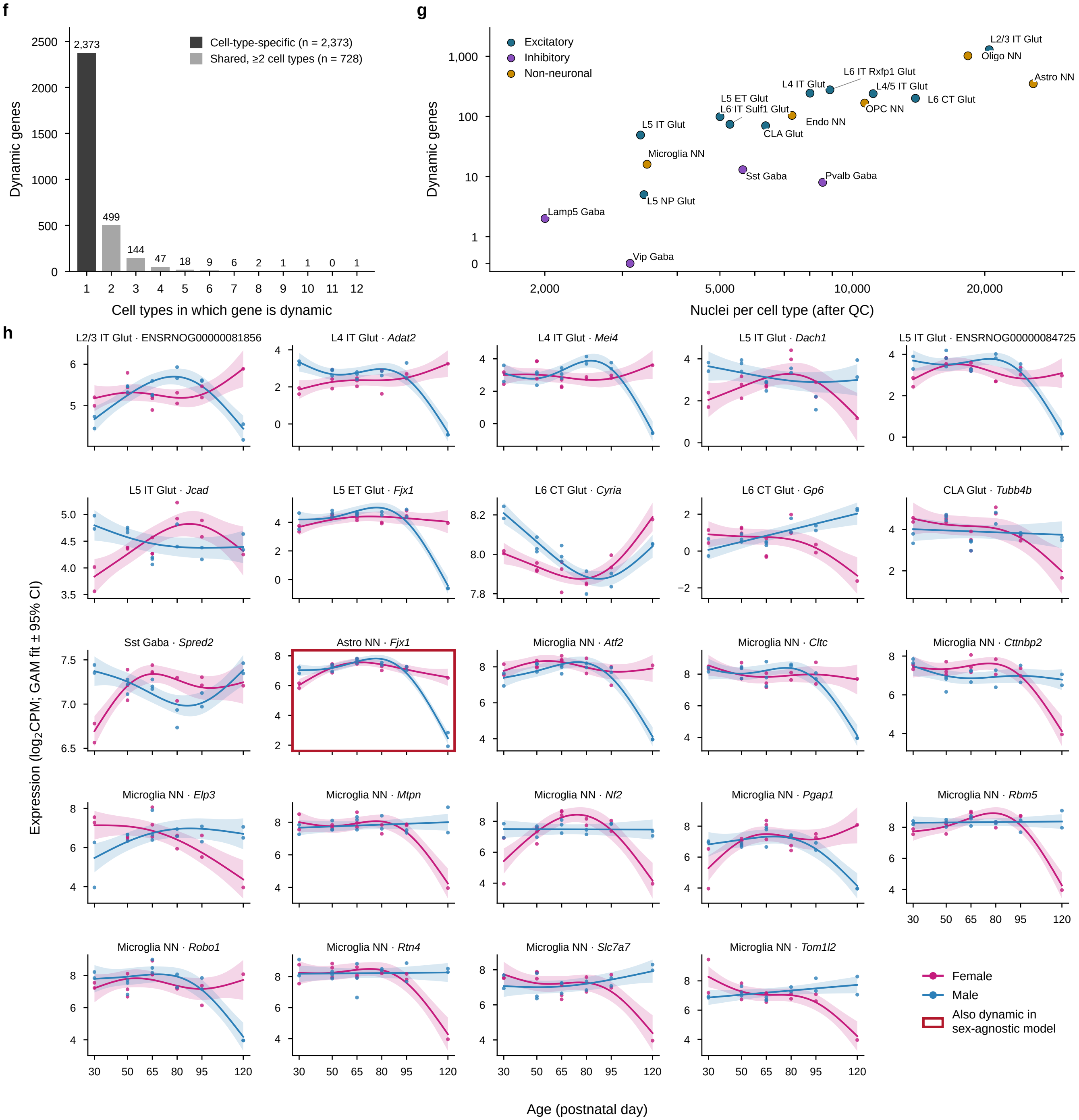

**Supplementary Figure 1: Cell type annotation, composition and age-varying gene expression in the adolescent rat OFC.** a) UMAP of 176,565 nuclei coloured by the 32 clusters. b) Expression of marker genes used to define cell types in ref. 21 in cell types defined in the present data. c) Expression of marker genes used to refine the MapMyCells annotation, projected onto the UMAP in a. d) UMAP coloured by age. e) Proportion of nuclei assigned to each of the 26 cell types at each age. f) Number of cell types in which each of the 3,101 dynamic genes was called dynamic (GAM, FDR < 0.05). g) Number of dynamic genes per cell type against the number of nuclei in that cell type, for the 19 cell types tested (log axes). h) GAM fits (line, ±95% CI) and per-animal pseudobulk expression (points) for males and females for the 24 genes classified as having sex-specific developmental dynamics. Red outline, gene also dynamic under the sex-agnostic model.

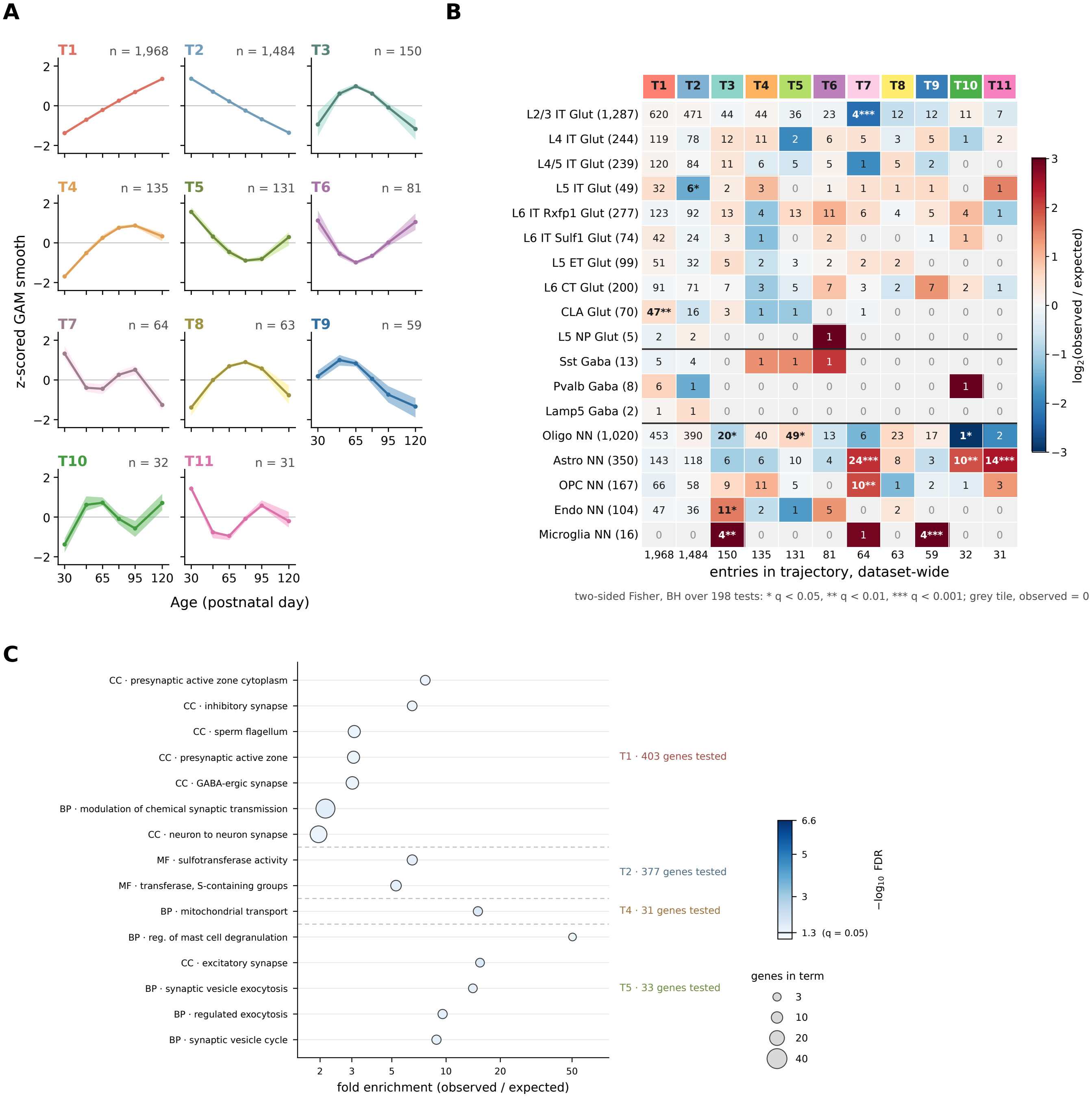

A
z-scored GAM smooth
Age (postnatal day)
T1 n = 1,968
T2 n = 1,484
T3 n = 150
T4 n = 135
T5 n = 131
T6 n = 81
T7 n = 64
T8 n = 63
T9 n = 59
T10 n = 32
T11 n = 31
2 0 −2
30 65 95 120

B
T1 T2 T3 T4 T5 T6 T7 T8 T9 T10 T11
L2/3 IT Glut (1,287) 620 471 44 44 36 23 4*** 12 12 11 7
L4 IT Glut (244) 119 78 12 11 2 6 5 3 5 1 2
L4/5 IT Glut (239) 120 84 11 6 5 5 1 5 2 0 0
L5 IT Glut (49) 32 6* 2 3 0 1 1 1 1 0 1
L6 IT Rxfp1 Glut (277) 123 92 13 4 13 11 6 4 5 4 1
L6 IT Sulf1 Glut (74) 42 24 3 1 0 2 0 0 1 1 0
L5 ET Glut (99) 51 32 5 2 3 2 2 2 0 0 0
L6 CT Glut (200) 91 71 7 3 5 7 3 2 7 2 1
CLA Glut (70) 47** 16 3 1 1 0 1 0 0 0 0
L5 NP Glut (5) 2 2 0 0 0 1 0 0 0 0 0
Sst Gaba (13) 5 4 0 1 1 1 0 0 0 0 0
Pvalb Gaba (8) 6 1 0 0 0 0 0 0 0 1 0
Lamp5 Gaba (2) 1 1 0 0 0 0 0 0 0 0 0
Oligo NN (1,020) 453 390 20* 40 49* 13 6 23 17 1* 2
Astro NN (350) 143 118 6 6 10 4 24*** 8 3 10** 14***
OPC NN (167) 66 58 9 11 5 0 10** 1 2 1 3
Endo NN (104) 47 36 11* 2 1 5 0 2 0 0 0
Microglia NN (16) 0 0 4** 0 0 0 1 0 4*** 0 0
1,968 1,484 150 135 131 81 64 63 59 32 31
entries in trajectory, dataset-wide
two-sided Fisher, BH over 198 tests: * q < 0.05, ** q < 0.01, *** q < 0.001; grey tile, observed = 0
$\log_2$(observed / expected)
3 2 1 0 −1 −2 −3

C
CC · presynaptic active zone cytoplasm
CC · inhibitory synapse
CC · sperm flagellum
CC · presynaptic active zone
CC · GABA-ergic synapse
BP · modulation of chemical synaptic transmission
CC · neuron to neuron synapse
T1 · 403 genes tested
MF · sulfotransferase activity
MF · transferase, S-containing groups
T2 · 377 genes tested
BP · mitochondrial transport
T4 · 31 genes tested
BP · reg. of mast cell degranulation
CC · excitatory synapse
BP · synaptic vesicle exocytosis
BP · regulated exocytosis
BP · synaptic vesicle cycle
T5 · 33 genes tested
2 3 5 10 20 50
fold enrichment (observed / expected)
$-\log_{10}$ FDR
6.6 5 3 1.3 (q = 0.05)
genes in term
3
10
20
40

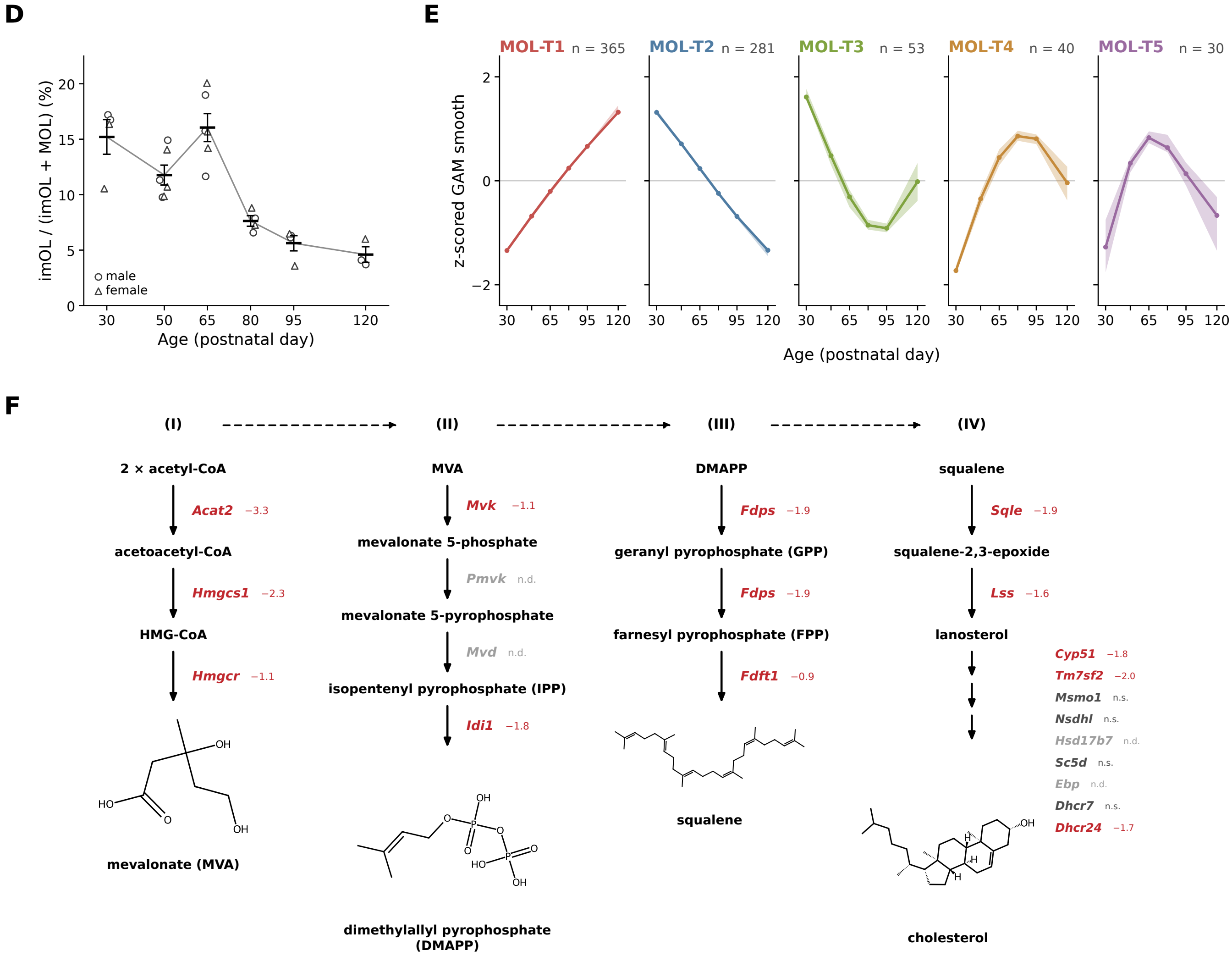

**Supplementary Figure 2: Trajectory shapes, their distribution across cell types, and the mature-oligodendrocyte (MOL) analysis.** a) Eleven developmental trajectories (T1–T11; k30 dynamic tree cut) recovered from the pooled set of dynamic genes. Each GAM smooth is z-scored across the six sampled ages. The line shows the mean across entries and the band shows the interquartile range. n is the number of gene × cell-type entries per trajectory (4,198 assigned; 26 unassigned not shown). b) Distribution of trajectory assignments across cell types. Tile colour is $\log_2$(observed / expected), where expected = (cell-type entries × trajectory entries) / total entries. Numbers in tiles are observed entries. Stars mark two-sided Fisher exact tests that are significant after BH correction over 198 tests (* FDR < 0.05, ** FDR < 0.01, *** FDR < 0.001). c) GO over-representation within L2/3 IT Glut trajectories (background = genes expressed in L2/3 IT Glut). Only trajectories with significant terms are shown. d) Fraction of immature oligodendrocyte-lineage cells (imOL = COP + NFOL + MFOL) among myelinating cells (imOL + MOL), one point per animal (circles, male; triangles, female). Bars show the per-age mean ± s.e.m. e) Developmental trajectories of the 788 MOL-pseudobulk dynamic genes (769 assigned to MOL-T1–T5; 19 unassigned not shown), plotted as in a. f) Cholesterol biosynthesis pathway with MOL-pseudobulk calls for each enzyme. Red, declining between P30 and P120. Dark grey, n.s. (tested, not dynamic). Light grey, n.d. (below the expression filter, not tested). Adapted from (28).

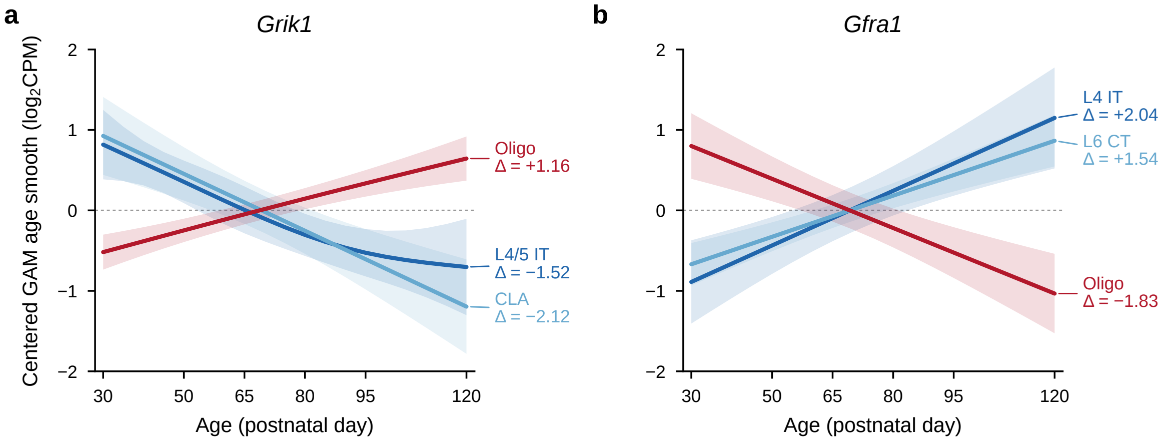

**Supplementary Figure 3. Temporally dynamic genes shared between cell classes may follow opposite developmental trajectories.** a) *Grik1* declines in excitatory neurons (L4/5 IT and CLA) but rises in oligodendrocytes. b) *Gfra1* rises in excitatory neurons (L4 IT and L6 CT) but declines in oligodendrocytes. Shaded bands are 95% confidence intervals. Δ is the net change in $log_2$CPM units in the fitted smooth from P30 to P120.

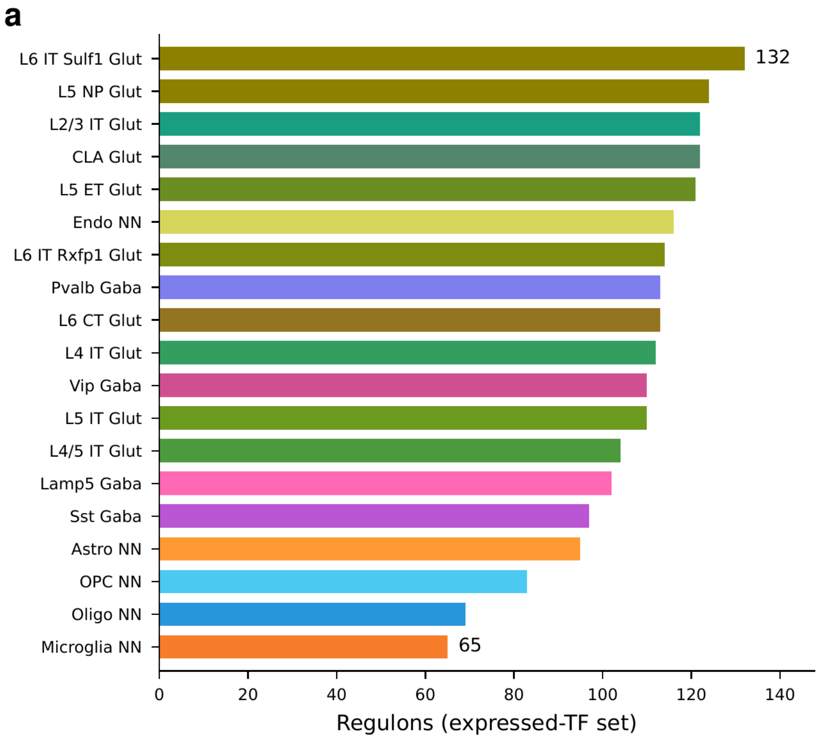

**Supplementary Figure 4: Distribution of regulons across cell type.** a) Number of regulons, in which the expression of the TF was non-zero in at least 1% of cells in the population, called by pySCENIC for each cell type.
